# The circadian protein PERIOD2 and p53 redundantly maintain deoxynucleotide pools before DNA replication

**DOI:** 10.64898/2026.12.18.775268

**Authors:** Elizaveta Kadukhina, Tatiana Boluarte, Alexey Zaitsev, Junco S. Warren, Carla V. Finkielstein

## Abstract

Nucleotide supply to the replisome is maintained by redundant inputs, a configuration that renders the contribution of any single regulator difficult to define, since loss of one is compensated by the others. Whether the circadian clock constitutes such an input, and what its loss entails for replication, remain open questions. Using an isogenic HCT116 series lacking the circadian protein PER2, the tumor suppressor p53, or both, we find that deoxyribonucleoside triphosphate (dNTP) pools are maintained in either single knockout but are reduced up to nine-fold in double knockout cells. In synchronized cells, three independent markers of cell cycle position place this deficit before S phase entry, upstream of the replication defects that follow. Double knockout cells sustain CHK1 phosphorylation and accumulate γH2AX through S phase without detectable CHK2 activation, a signature consistent with impaired fork progression rather than double-strand breaks. Single-cell tracking reveals extension of S and G2/M with increased multinucleation. Consistent with lesions persisting beyond the cycle in which they arise, PER2-deficient cells carry more 53BP1 foci in both replicating and non-replicating nuclei. Each single knockout alters nucleotide metabolism gene expression in a distinct pattern, consistent with either input sufficing to maintain the pools in the absence of the other. These observations support a model in which PER2 and p53 jointly sustain a metabolic state permissive for replication rather than gating cell cycle transitions, with the consequences of circadian disruption surfacing once a second safeguard is absent.

**Significance:** Shift work and other disruptions of the daily biological clock are associated with increased cancer risk, but the cellular basis has been unclear. Accurate DNA duplication in dividing cells depends on a balanced supply of the four dNTPs. That supply is safeguarded by more than one system, and removing any single safeguard therefore usually has no visible effect. We find that the clock protein PER2 and the tumor suppressor p53 act as redundant safeguards of the dNTP supply. Removing either alone leaves the supply intact, whereas removing both depletes it before DNA duplication begins, and cells lacking both replicate their DNA under stress and divide abnormally. Clock disruption may therefore matter most in tumors that have already lost p53.

## Introduction

The biochemical networks regulating mammalian cell function are redundant by design, a property that buffers them against mutations and other perturbations. When a function is maintained by two independent inputs, loss of either does not reveal its contribution, since compensatory mechanisms allow the other to maintain the phenotype. DNA replication presents this conundrum in a tractable form. Redundancy operates at several levels of replication control, from the excess of licensed origins over those actually used, through the parallel kinase inputs that restrain and trigger initiation, to the checkpoint pathways that redistribute firing when forks stall (1). The same architecture governs the supply of precursors to the replisome, since deoxyribonucleoside triphosphates (dNTPs) are produced by parallel *de novo* and salvage routes, drawn from several compartments and carbon sources, and controlled both transcriptionally and allosterically (2). Inhibiting one route is therefore often insufficient, since cells switch to another to sustain replication (3). What must be delivered is not simply nucleotides but nucleotides in correct proportions. Faithful genome duplication demands the balanced composition of all four dNTP pools, and even modest perturbations in pool ratios elevate mutation rates and compromise genome stability (4, 5). Insufficiency impedes fork progression and is by itself sufficient to induce replication stress (6–8), and the stress it produces is distinguishable in character, since nucleotide depletion elicits it without detectable double-strand break formation (9). Nucleotide metabolism is accordingly recognized as a near-universal dependency of proliferating cells (10).

Two such inputs arise from the circadian clock and the p53 pathway. Circadian output has been linked to nucleotide biosynthesis, since metabolite levels oscillate in mouse liver alongside rhythmic expression of the biosynthetic enzymes (11). In colorectal cancer cells, BMAL1 has been reported to control pyrimidine metabolism through transcriptional regulation of uridine monophosphate synthetase 2 (*UMPS*), uridine-cytidine kinase 2 (*UCK2*) and uridine phosphorylase 2 (*UPP2*) (12, 13), and circadian expression of nucleotide biosynthetic genes has been described in other transformed cells (13). In both cases, the evidence rests on BMAL1, whose loss impairs cell growth across in diverse contexts regardless of circadian status (14, 15), leaving open how much of this control is circadian. The second input is p53, which governs the response to replication stress; in its absence, cells become dependent on ATR and CHK1 signaling (16). These two pathways are physically connected through PER2, which binds p53 and modulates its stability and transcriptional activity (17, 18), identifying PER2 as a plausible point of functional interaction between them. That possibility is reinforced by how the two are altered in tumors. *PER2* is consistently downregulated in multiple tumor types, including colorectal cancer, with lower expression associated with higher stage and worse prognosis (19–22). Colon adenocarcinoma also carries frequent loss of the second input, with *TP53* mutated in up to 60% of cases (23). Clock disruption *in vivo* likewise accelerates tumor progression when driver mutations are already present rather than initiating tumorigenesis independently (24–26). Buffering between the two inputs would predict that dNTP pools remain intact when either is lost alone.

A pool disturbance sufficient to slow forks would carry consequences beyond S phase, and these implicate p53 a second time. Replication stress produces DNA lesions that, if carried into mitosis, promote chromosome mis-segregation and cytokinesis failure, generating binucleate cells with tetraploid genome content (27). A p53-dependent barrier normally restrains proliferation of the resulting cells (28). That consequence is not rare, since whole-genome doubling, inferred from clonal tumor copy-number profiles, occurs in approximately one third of human tumors (29).

We asked whether PER2 contributes to the maintenance of dNTP pools in a manner that is redundant with p53, that is, apparent only when the second input is absent as well, using an isogenic HCT116 series lacking PER2, p53, or both. Loss of *TP53* provides a background in which colorectal tumors commonly arise and removes the barrier that would otherwise limit proliferation of mitotically defective cells. The same series therefore also allowed us to ask whether PER2 contributes to the fidelity of division. We measured dNTP pools and pathway intermediates before and during S phase, followed replication and checkpoint markers through a synchronized cycle, and tracked cell cycle progression and division in single cells. These comparisons test whether a circadian protein contributes to the metabolic conditions that permit replication, and whether that contribution becomes apparent only once p53 is lost.

## Results

### Combined loss of PER2 and p53 is associated with slower proliferation and delayed S and G2 progression

To determine whether PER2 loss affects cell proliferation in a p53-deficient background, we compared four isogenic HCT116 colon carcinoma cell lines, wild type (WT), *TP53*^−/−^, *PER2*^−/−^, and *TP53*^−/−^/*PER2*^−/−^ (double knockout), each validated by immunoblotting for PER2 and p53 (Fig. S1*A*). WT cells exhibited a doubling time of 15.93 ± 0.55 h (mean ± SD), consistent with previous reports (30, 31). Both single knockouts proliferated more slowly (*TP53*^−/−^ 18.48 ± 0.80 h and *PER2*^−/−^ 20.26 ± 1.21 h), and the double knockout showed the longest doubling time (21.69 ± 1.36 h), exceeding either single knockout (Fig. 1*A*). The same direction of effect was obtained with two additional double knockout clones, one generated with an independent guide RNA (Fig. S1*A*), indicating that the growth defect is not clone-specific. In NIH3T3 mouse fibroblasts, doubling times were comparable in WT (23.75 ± 2.08 h), *Trp53*^−/−^ (22.84 ± 0.31 h) and *Per2*^−/−^ cells (21.97 ± 2.05 h), whereas *Trp53*^−/−^ cells transfected with si*Per2* proliferated more slowly than all three (29.88 ± 0.23 h; adjusted p = 0.006, < 0.001 and 0.035, respectively) (Fig. S1*B*). A partial reduction of PER2 was likewise sufficient in HCT116 cells. In an independent live-cell imaging experiment, disruption of a single *PER2* allele on a *TP53*-null background lengthened doubling time relative to WT (19.12 ± 1.02 h versus 14.38 ± 0.29 h), and complete loss of PER2 lengthened it further (24.23 ± 1.35 h) (Fig. S1*C*). The proliferative defect associated with combined PER2 and p53 deficiency is therefore not confined to a single clone, guide RNA or cell type, and does not require complete loss of PER2.

**Fig. 1.**
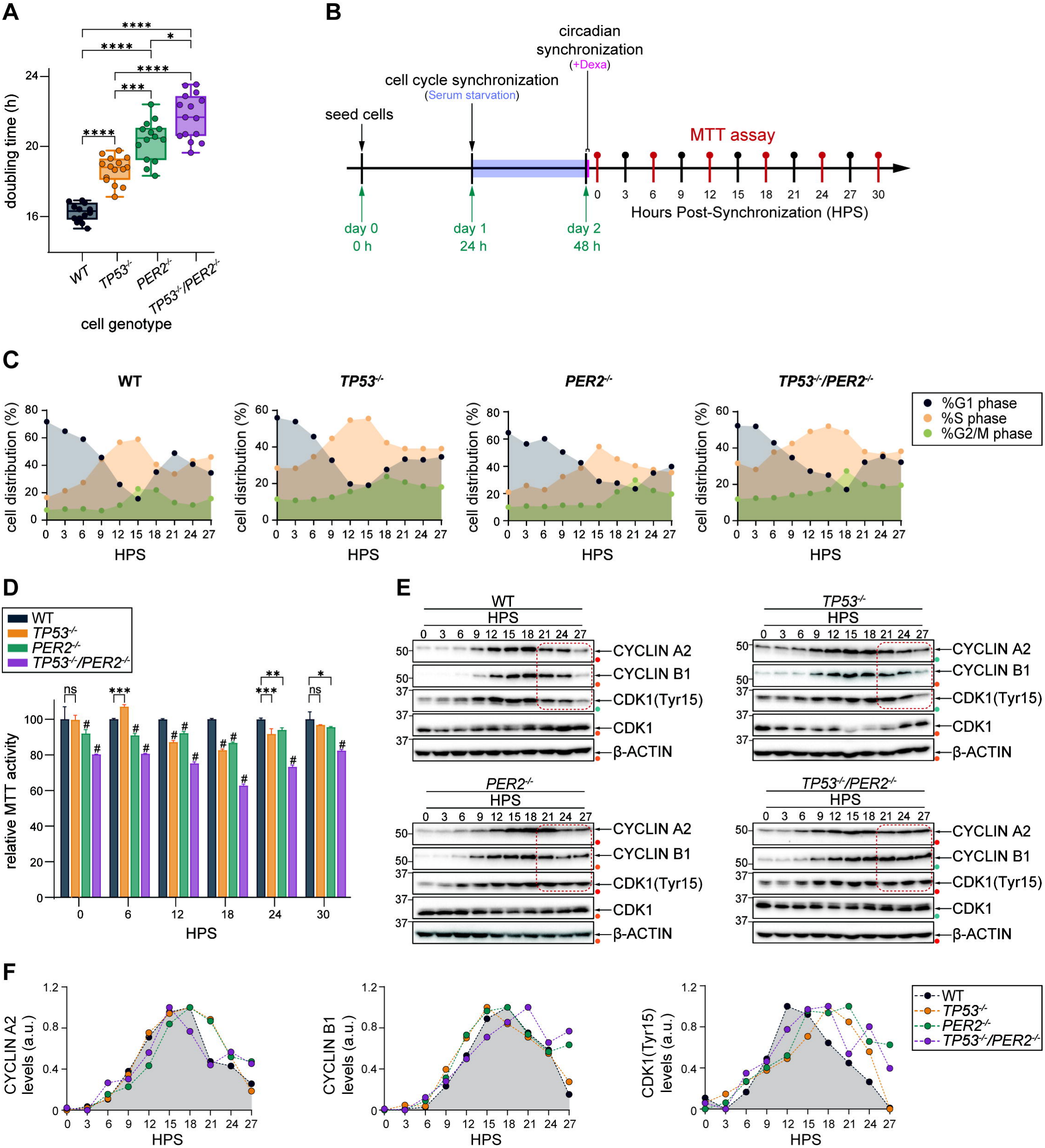
Combined loss of PER2 and p53 is associated with slower proliferation and altered S/G2/M marker dynamics. All experiments used four isogenic HCT116 cell lines, wild type (WT), *TP53*^−/−^, *PER2*^−/−^ and *TP53*^−/−^/*PER2*^−/−^ (double knockout). (*A*) Population doubling time. Cells were seeded at identical density and collected at regular intervals, with collection windows adjusted per line to ensure sampling within exponential phase. Population doubling time was estimated from the slope of log_2_-transformed cell counts versus time for each replicate using linear regression (R^2^ > 0.9 for all fits). Boxes show the median and 25^th^-75^th^ percentiles, whiskers show minimum and maximum, and each point represents an independent biological experiment (WT, *PER2*^−/−^, and *TP53*^−/−^/*PER2*^−/−^ n = 14; *TP53*^−/−^ n = 15). Mean ± SD values are given in the text. Statistical analysis, Brown-Forsythe ANOVA with Games-Howell post-hoc test applied to all pairwise comparisons. * p<0.05; *** p<0.001; **** p<0.0001. (*B*) Schematic of the cell cycle and circadian clock synchronization protocol. Cells were seeded at identical density on Day 0 and grown for 24 h (Day 0–1). Cell cycle synchronization was achieved by incubation in serum-free media for 24 h (Day 1–2), which enriches the population in G1 phase. On Day 2, cells were pulsed with 200 nM dexamethasone (Dex) in complete medium for 1 h to synchronize the circadian clock, then washed and returned to complete medium. Time is reported as hours post synchronization (HPS), measured from dexamethasone washout. Cells were sampled every 3 h from 0 to 27 HPS for all assays except MTT, and every 6 h from 0 to 30 HPS for MTT. Red marks indicate MTT sampling times (0–24 HPS time points were also sampled for the other assays; 30 HPS was sampled for MTT only). Black marks indicate time points sampled only for assays other than MTT. (*C*) Cell cycle distribution of synchronized HCT116 cells assessed by propidium iodide staining and flow cytometry following the protocol in (*B*). DNA content was fitted using the Watson Pragmatic algorithm to determine %G1, %S, and %G2/M at each timepoint. All four lines were G1-enriched at 0 HPS, with residual S and G2/M populations that differed between genotypes. Y-axis ranges differ between panels (0-80% for WT and *PER2*^−/−^; 0-60% for *TP53*^−/−^ and *TP53*^−/−^*/PER2*^−/−^). (*D*) MTT reduction of synchronized HCT116 cells was assessed following the protocol in (*B*). Values are expressed as a percentage of WT at each timepoint and are mean ± SD of three technical replicates. Statistical comparisons versus WT, two-way ANOVA with Dunnett’s post-hoc test. ns, not significant; * p< 0.05; ** p< 0.01; *** p< 0.001, ****p< 0.0001. Symbols above brackets denote the comparison indicated; the symbol # directly above a bar denotes that genotype versus WT at the same timepoint. MTT reduction reflects both cell number and per-cell metabolic activity, and the genotypes differ in doubling time (*A*), therefore these values are not a measure of per-cell metabolic activity alone. (*E*) Cell cycle marker expression in synchronized HCT116 cells assessed by western blot following the protocol in (*B*). Equal amounts of proteins were resolved by SDS-PAGE and probed for CYCLIN A2, CYCLIN B1, phospho-CDK1(Tyr15), and CDK1, with β-actin as loading control in all four genotypes. Molecular weights are given in kDa. Proteins of overlapping molecular weight were resolved on separate membranes. Colored dots at the right of each blot identify the membrane on which that signal was obtained. Blots marked with the same color were developed from the same membrane, including blots shown in the corresponding genotype panel of Fig. S2 (WT, Fig. S2*A*; *TP53*^−/−^, Fig. S2*B*; *PER2*^−/−^, Fig. S2*C*; *TP53*^−/−^*/PER2*^−/−^, Fig. S2*D*). Colors are assigned independently within each genotype panel and do not correspond between genotypes. Red dashed frames mark 21–27 HPS in all four panels. Within this window, CYCLIN A2, CYCLIN B1 and phospho-CDK1(Tyr15) signals remain elevated in *TP53*^−/−^/*PER2*^−/−^ cells. Blots are representative of two independent experiments. (*F*) Quantification of CYCLIN A2, CYCLIN B1, and phospho-CDK1(Tyr15) from (*E*). Band intensities were normalized to the loading control shown in the corresponding panel of (*E*) and plotted as min-max scaled values. As each series is scaled independently, these plots support comparison of timing but not of amplitude between genotypes or proteins. Data are mean of three repeated densitometric measurements of a single blot per timepoint; no statistical comparison was performed. Grey shading marks the wild-type curve. Abbreviations: Dex, dexamethasone; HPS, hours post synchronization; MTT, 3-(4,5-dimethylthiazol-2-yl)-2,5-diphenyltetrazolium bromide.

To bring all four genotypes to a common starting point, HCT116 cells were synchronized by serum starvation followed by a dexamethasone pulse (+Dexa) and sampled at 3 h or 6 h intervals over 27–30 h, spanning approximately one cell cycle and one circadian oscillation (Fig. 1*B*). All four lines were G1-enriched at 0 h post-synchronization (HPS, Fig. 1*C*). Flow cytometry analysis of DNA content revealed genotype-specific differences in cell cycle progression (Fig. 1*C*). In WT cells, the G1/S transition was evident by 9 HPS, with the S-phase population peaking between 12-15 HPS and returning toward G1 by 24 HPS (Fig. 1*C*, left panel). Double knockout cells retained approximately 50% of the population in S phase from 12 to 21 HPS (Fig. 1*C*, right panel). *TP53*^−/−^ cells followed a trajectory close to WT, while *PER2*^−/−^ cells showed delayed S-phase accumulation with the peak shifted to 15-18 HPS (Fig. 1*C*, middle panels).

In WT cells, PER2 protein was maximal at 3 HPS, undetectable from 12 to 18 HPS, and maximal again at 24 HPS, consistent with the dexamethasone pulse having initiated a circadian oscillation (Fig. S2*A*). A comparable pattern was present in *TP53*^−/−^ cells (Fig. S2B), whereas PER2 was undetectable at every time point in the two PER2-null lines (Fig. S2*C* and S2*D*). BMAL1 protein was detected at all time points in all four genotypes, with less conspicuous variation in abundance than PER2 (Fig. S2*A-D*).

MTT signal, which depends on both cell number and per-cell reducing activity, differed from WT in all three knockout lines, with the timing and magnitude varying by genotype (Fig. 1*D*). *TP53*^−/−^ cells showed a transient rise at 6 HPS followed by a decline that returned to WT levels by 30 HPS. *PER2*^−/−^ cells declined more sharply, with a trough between 12 and 18 HPS. Double knockout cells showed the largest and most sustained reduction, with the signal reaching approximately 40% below WT at 18 HPS, lower than either single knockout at any time point.

Cell cycle marker expression was consistent with S and G2 elongation in double knockout cells (Fig. 1*E* and *F*). CYCLIN E1 and p21 levels declined at 9 HPS in all four genotypes (Fig. S2*A*-*D*), consistent with a comparable timing of S phase entry among genotypes (Fig. S2*E*). *TP53*^−/−^ cells showed a 3 h shift in the phospho-CDK1(Tyr15) peak but otherwise resembled WT (Fig. 1*E*, upper panels, and *F*). *PER2*^−/−^ cells showed delayed decline of CYCLIN A2 and CYCLIN B1 and delayed phospho-CDK1(Tyr15) dephosphorylation, consistent with prolonged S and G2 phases (Fig. 1*E*, lower left panel, and *F*). In double knockout cells, CYCLIN A2, CYCLIN B1, and phospho-CDK1(Tyr15) remained elevated past 21 HPS, consistent with accumulation in late S phase and with G2 and with persistence of the inhibitory CDK1 phosphorylation that normally resolves at mitotic entry (Fig. 1*E*, lower right panel, and *F*). This pattern aligns with the shifted S-phase peak observed by flow cytometry at 15-18 HPS and is consistent with S phase elongation, rather than late S and G2 accumulation, being the principal contributor in PER2-deficient cells. To ask whether the sustained inhibitory CDK1 phosphorylation in double knockout cells reflects increased WEE1, the kinase responsible for that modification, we examined WEE1 protein through the same time course (Fig. S2*F*). WEE1 rose between 3 and 12 HPS and declined thereafter in all four genotypes. Values were comparable between genotypes through 21 HPS, and lower in *TP53*^−/−^*/PER2*^−/−^ than in WT at 24 and 27 HPS (Fig. S2*G*). No statistical comparison was performed.

Double knockout cells showed the longest doubling time of the four lines, 5.76 h longer than WT and significantly longer than either single knockout (Fig. 1*A*). The combined increase was smaller than the sum of the two single increases (2.55 h and 4.33 h). Together, these data identify a joint requirement for PER2 and p53 in sustaining proliferation and locate the defect of the double knockout in S and G2.

### Loss of PER2 in a p53-deficient background is associated with S phase elongation and replication stress markers

Flow cytometry and protein marker analysis cannot unambiguously distinguish late S phase elongation from G2 accumulation. DNA-content models estimate S-phase fraction from intermediate DNA content region after fitting G1 and G2/M peaks, and CYCLIN A2 and CYCLIN B1 are expressed in both S and G2 phases (32). To measure S phase duration directly, independent of synchronization and of population averaging, we used sequential EdU and BrdU labeling in asynchronous cells (33) (Fig. S3*A*). S phase was significantly longer in double knockout than WT cells (WT 9.29 ± 0.44 h; *TP53*^−/−^/*PER2*^−/−^ 12.61 ± 0.80 h; Kruskal-Wallis with Dunn’s post hoc test, p = 0.0038; Fig. 2*A*). Both single knockouts showed intermediate durations that did not reach significance (*TP53*^−/−^ 10.48 ± 0.53 h; *PER2*^−/−^ 10.58 ± 0.58 h) compared to WT. The 3.32 h extension of S phase in double knockout cells accounts for part of their 5.76 h increase in doubling time (Fig. 1*A*). Population doubling time reflects both the duration of the cycle and the fraction of cells that complete it, and we return to the contribution of each with single-cell imaging.

**Fig. 2.**
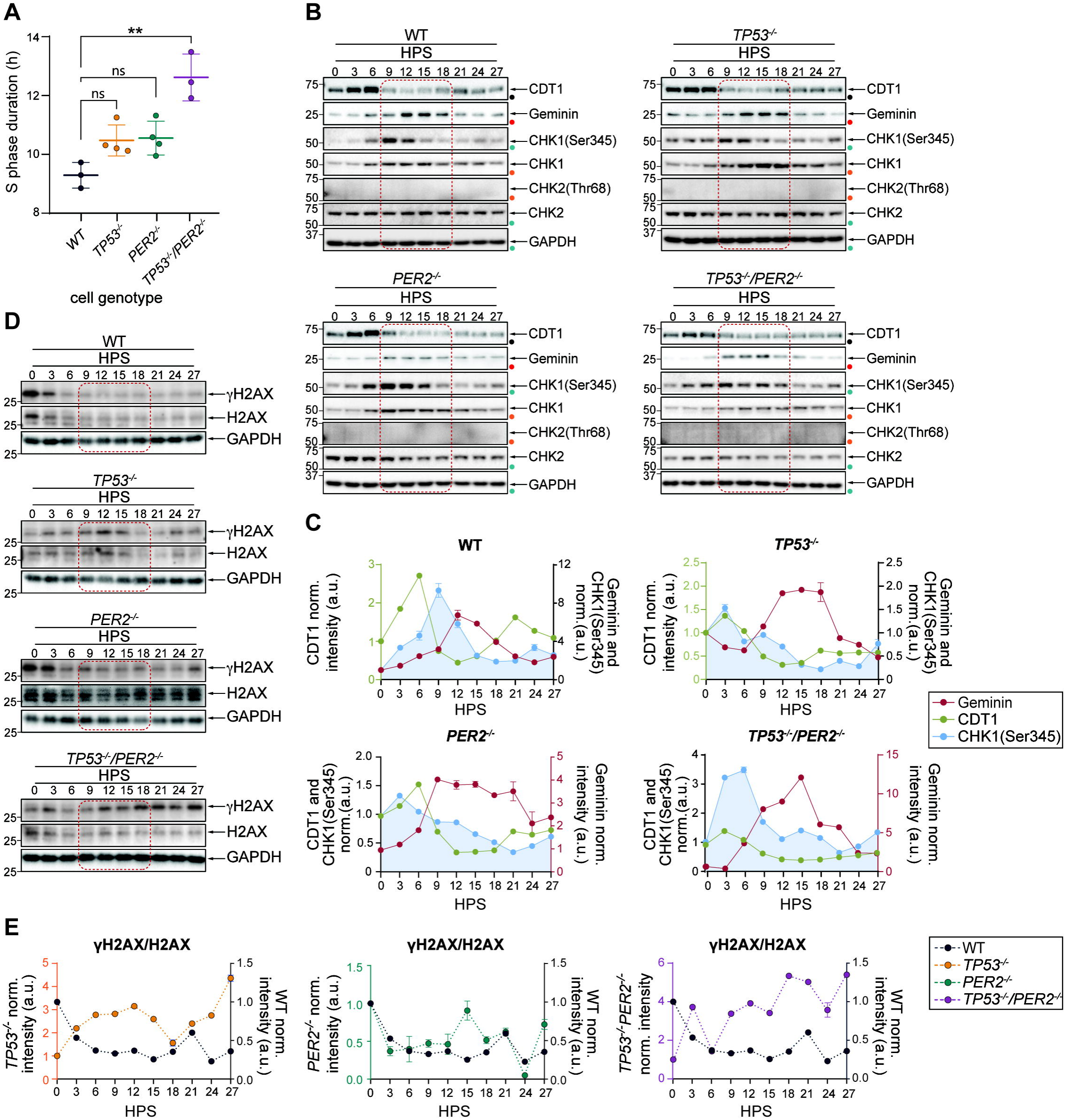
Combined loss of PER2 and p53 is associated with longer S phase accompanied by replication stress and DNA damage markers. (*A*) S-phase duration was measured by sequential EdU/BrdU labeling in asynchronous cells (protocol schematic in Fig. S3*A*). The fraction of EdU-positive cells that remained BrdU-positive (EdU^+^BrdU^+^/[EdU^+^ + EdU^+^BrdU^+^]) was quantified by flow cytometry and plotted against chase time. S-phase duration (TS) was determined as the x-intercept of the linear regression for each biological replicate. *TP53*^−/−^/*PER2*^−/−^ cells show the longest S-phase duration. Data are mean ± SD with each point representing one biological replicate (WT and *TP53*^−/−^/*PER2*^−/−^ n = 3; *PER2*^−/−^ and *TP53*^−/−^ n = 4). Statistical analysis, Kruskal-Wallis test with Dunn’s post-hoc comparisons against WT (p = 0.0009). ns, not significant, ** = p = 0.0038. Effect sizes (Hedges’ g), WT vs *TP53*^−/−^ 2.02, 95% CI [0.38; 3.67]; WT vs *PER2*^−/−^ 2.06, 95% CI [0.40; 3.72]; WT vs *TP53*^−/−^/*PER2*^−/−^ 4.11, 95% CI [1.46; 6.77]. (*B*) Replication stress markers in synchronized HCT116 cells were assessed by immunoblotting following the protocol in Fig. 1*B*. Equal amount of protein (30 µg) was resolved by SDS-PAGE and probed for cell cycle markers (CDT1, Geminin) and replication checkpoint proteins (CHK1, phospho-CHK1(Ser345), CHK2, phospho-CHK2(Thr68)), with GAPDH as loading control. Molecular weights are given in kDa. Proteins of overlapping molecular weight were resolved on separate membranes. Colored dots at the right of each blot identify the membrane on which that signal was obtained. Blots marked with the same color were developed from the same membrane, including the loading controls shown in the corresponding genotype panel of Fig. S3*B*. Colors are assigned independently within each genotype panel and do not correspond between genotypes. The red dashed frame (9–18 HPS) marks the S-phase window of WT cells and is overlaid on all genotypes as a temporal reference. (*C*) Quantification of CDT1, Geminin, and phospho-CHK1(Ser345) from (*B*). Phospho-CHK1(Ser345) was normalized to total CHK1 to account for cell-cycle-dependent fluctuations in CHK1 levels; normalization to loading control alone (GAPDH) is provided in Fig. S3*C*. Values are expressed relative to 0 HPS. All four panels use two y-axes. In the WT and *TP53*^−/−^ panels, CDT1 is plotted on the left y-axis and phospho-CHK1(Ser345)/CHK1 and Geminin on the right. In the *PER2*^−/−^ and *TP53*^−/−^/*PER2*^−/−^ panels, CDT1 and phospho-CHK1(Ser345)/CHK1 are plotted on the left y-axis and Geminin on the right. Axis ranges differ between panels. Shading marks the phospho-CHK1(Ser345)/CHK1 series. Data represent the mean of three repeated densitometric measurements of a single blot per timepoint; error bars, where shown, indicate the SD of these repeated measurements. As each series is expressed relative to its own 0 HPS value and plotted on an independently scaled axis, these plots compare temporal dynamics and do not compare amounts between genotypes. (*D*) DNA damage markers in synchronized HCT116 cells assessed by immunoblotting following the protocol in Fig. 1*B*. Equal amounts of protein (50 μg) were resolved by SDS-PAGE and probed for γH2AX and H2AX, with GAPDH as loading control. γH2AX, H2AX and GAPDH were probed on the same membrane after stripping. Molecular weights are given in kDa. The red dashed frame (9–18 HPS) marks the S-phase window of WT cells and is overlaid on all genotypes as a temporal reference. (*E*) Quantification of γH2AX from (*D*), normalized to H2AX and loading control and expressed relative to 0 HPS value of the same genotype. Data represent mean of three repeated densitometric measurements per timepoint; error bars, where shown, indicate the SD of these repeated measurements. Each of the three panels plots one knockout line on the left y-axis and WT on the right y-axis. Left panel, *TP53*^−/−^; middle panel, *PER2*^−/−^; right panel, *TP53*^−/−^/*PER2*^−/−^. WT data are the same in the three panels. Left y-axis ranges differ between panels. As each genotype is expressed relative to its own 0 HPS value and plotted on its own axis, these plots compare temporal dynamics within genotypes and do not compare γH2AX amounts between genotypes. Abbreviations: HPS, hours post synchronization; Ts, S-phase duration.

To determine whether S phase elongation is accompanied by replication stress, we examined phospho-CHK1(Ser345) and γH2AX in synchronized cells, using CDT1 and Geminin to assign marker dynamics to cell cycle phases (Fig. 2*B*-*D*) (34). CDT1 loss coincided with Geminin accumulation by 9 HPS in all genotypes, consistent with a common timing of the G1/S transition (Fig. 2*B* and *C*, Fig. S3*B*). In WT cells, Geminin declined at 15 to 18 HPS (peak at 12 HPS) and CDT1 began to reaccumulate at 18 HPS, placing S phase between 9 and 18 HPS (Fig. 2*C*, upper left panel), in agreement with both flow cytometry (Fig. 1*C*) and the EdU/BrdU measurements (Fig. 2*A*). γH2AX was elevated at 0 HPS, declined through S phase and slightly increased at 21 HPS, a pattern more consistent with the mitotic H2AX phosphorylation described previously than with progressive damage accumulation (35) (Fig. 2*D*, upper panel and Fig. S3*C*, γH2AX panel).

Phospho-CHK1(Ser345) in *TP53*^−/−^ cells remained near its starting level throughout G1 and S phase, without the replication-associated pulse seen in WT (Fig. 2*B* and *C*, upper right panel). γH2AX rose from 0 to 12 HPS, declined at 15 to 18 HPS, and rose again to its maximum at 27 HPS, remaining above its 0 HPS level for most of the time course (Fig. 2*E*, left panel), in contrast to the decline described in WT (Fig. 2*D*, upper panel and Fig. S3*C*, γH2AX panel). Despite this evidence of ongoing replication stress, cell cycle progression remained close to WT, with the Geminin maximum shifted by a single sampling interval (15 versus 12 HPS in WT), consistent with the 3 h lag seen in Fig. 1 (Fig. 2*C*, upper right panel).

*PER2*^−/−^ cells retained Geminin through 21 HPS, a longer interval than in *TP53*^−/−^ cells (Fig. 2*B* and *C*, lower left panel). Total CHK1 was higher than WT at 9 and 12 HPS, which accounts for the absence of a replication-associated pulse in phospho-CHK1(Ser345) after normalization to total protein (Fig. S3*C*, CHK1 panel). When normalized to loading control alone, phospho-CHK1(Ser345) showed a waveform comparable in timing to WT but with slower decay past 9 HPS (Fig. S3*C*, CHK1(Ser345) panel), consistent with prolonged CHK1 activation that is obscured by the change in total CHK1 (Fig. S3*C*, CHK1 panel). γH2AX remained at or below its 0 HPS level throughout, with a transient peak at 15 HPS, and did not show the progressive rise seen in *TP53*^−/−^ cells (Fig. 2*D* and *E*, and Fig. S3*C*, γH2AX panel). Prolonged CHK1 activation in these cells is therefore not accompanied by a comparable increase in γH2AX.

The double knockout displayed a pattern distinct from both single knockouts. Geminin peaked at 15 HPS and declined stepwise thereafter, with a plateau at 18 to 21 HPS and a further fall at 24 HPS, while CDT1 failed to reaccumulate, a combination inconsistent with canonical G2 progression and mitotic entry (36) (Fig. 2*B* and *C*, lower right panel). Phospho-CHK1(Ser345) was elevated from 3 HPS and remained above its starting level through S phase, without the discrete pulse seen in WT at 9 HPS (Fig. 2*B* and Fig. S3*C*). Its maximum fell at 3 to 6 HPS when normalized to total CHK1 and at 9 HPS when normalized to loading control alone (Fig. 2*C*, lower right panel, and Fig. S3*C*). γH2AX was elevated from 3 HPS onward, apart from a transient fall at 6 HPS, and rose further from 18 HPS to the end of the time course (Fig. 2*D* and *E*, and Fig. S3*C*, γH2AX panel). Unlike *PER2*^−/−^ cells, in which prolonged CHK1 activation occurred without a comparable rise in γH2AX, the double knockout accumulated both markers from before S phase entry.

Phospho-CHK2(Thr68) was not detected at any time point in any of the genotypes analyzed, whereas total CHK2 was detected throughout (Fig. 2*B*). Elevated CHK1 phosphorylation without detectable CHK2 phosphorylation is consistent with an ATR-dependent, fork-associated response rather than one initiated by double-strand breaks (Fig. 2*B* and Fig. S3*C*). γH2AX accumulates at stalled and collapsed forks as well as at double-strand breaks (37–39). Its elevation therefore does not by itself distinguish the two. Together, the failure of CDT1 to reaccumulate despite Geminin decline, the elevated CHK1 phosphorylation, and the rise in γH2AX are consistent with double knockout cells progressing through S phase under persistent replication stress and entering an aberrant S to G2 transition. What remains unresolved is the source of the stress.

### Nucleotide metabolism gene expression is altered in a genotype-specific manner

Fork progression is sensitive to nucleotide availability, and imbalance of the nucleotide pools alone is sufficient to slow forks and induce replication stress (6–8). Both p53 and the circadian clock have been reported to influence nucleotide metabolism, which raises the possibility that their combined loss acts on nucleotide supply (11, 40). We therefore measured steady-state transcript abundance for enzymes of the pyrimidine and purine biosynthetic pathways (Fig. S4*A* and S4*B*) in all four genotypes at two cell cycle phases, G1 phase (4 HPS) and mid to late S phase (16 HPS), which coincide with the peak and trough of PER2 protein in WT cells (Fig. S2*A*). Transcript changes are summarized in Fig. 3*A*, with complete gene-level data in Fig. S4*C*. Comparisons throughout are with WT at the matched time point.

**Fig. 3.**
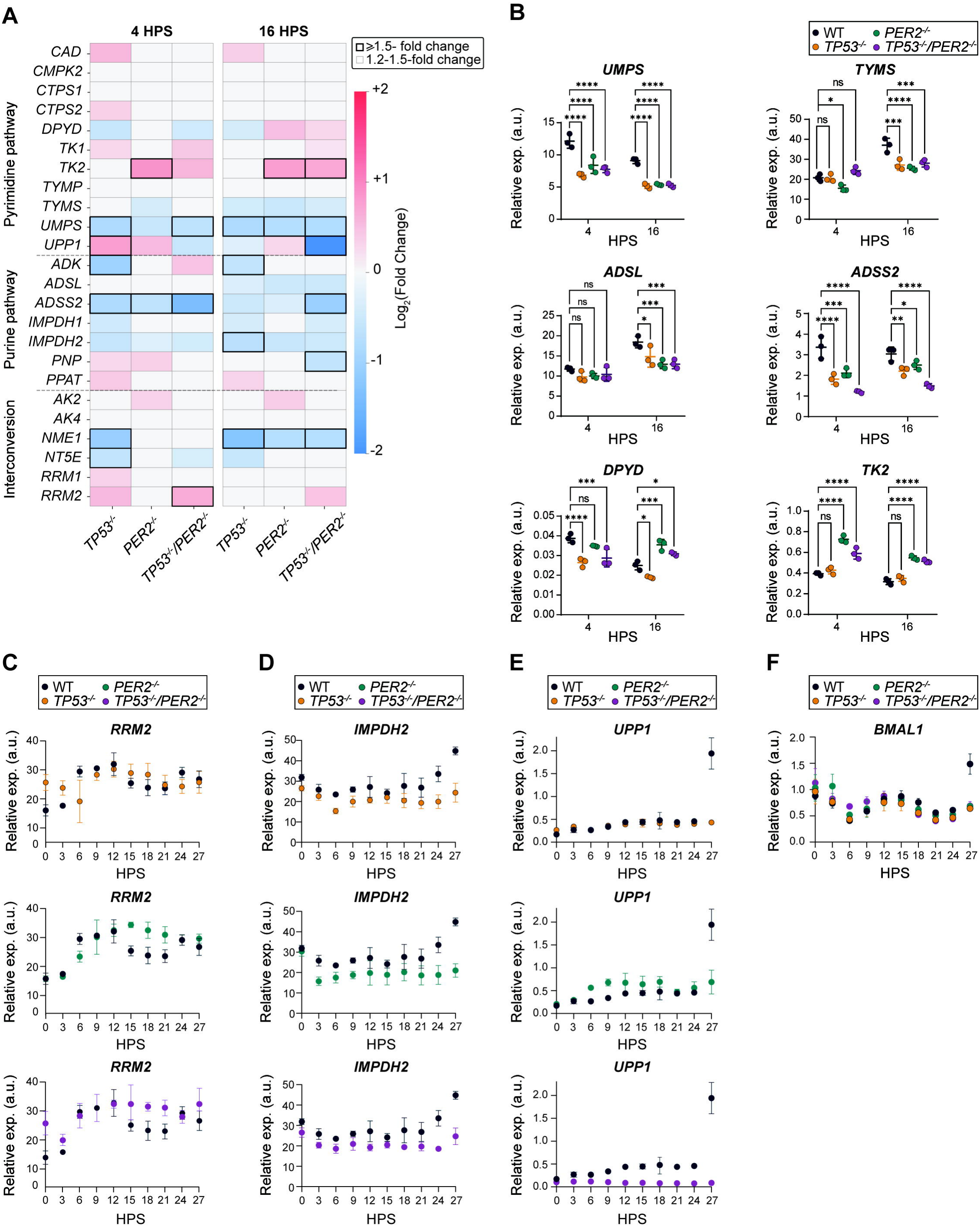
Loss of PER2, p53, or both is associated with genotype-specific changes in nucleotide metabolism gene expression. (*A*) Heatmap summarizing mRNA expression of selected nucleotide metabolism enzymes in the three knockout lines relative to WT at 4 HPS (G1-enriched population, PER2 protein peak) and 16 HPS (mid/late S-phase, PER2 protein trough, Fig. S2*A*). Gene-level data for the genes not shown in (*B*) are provided in Fig. S4*C*. Genes are organized by pathway (pyrimidine metabolism, purine metabolism, and interconversion), separated by dashed lines. Color scale represents log_2_ fold change relative to WT (blue, lower; red, higher); values beyond ±2 are displayed at the scale limit. Only comparisons with p < 0.05 are colored, and non-significant comparisons are shown in white. Bold black borders indicate ≥1.5-fold changes; gray borders indicate 1.2–1.5-fold changes, no border indicates < 1.2-fold (colored). Statistical analysis, two-way ANOVA (factors, cell line and time post synchronization) with Šídák correction for post-hoc comparisons against WT within each time point. n= 3 biological replicates. (*B*) Relative expression of six representative genes from (*A*), selected to illustrate distinct patterns of change among genotypes. Relative expression is 2^-ΔCt^ normalized to *TBP*. Data are mean ± SD with individual biological replicates shown (n= 3). Statistical analysis as described in (*A*). ns, not significant; * p < 0.05; ** p < 0.01; *** p < 0.001; **** p < 0.0001. *UMPS*, lower in all three knockout lines at both timepoints. *TYMS*, lower in with *PER2*^−/−^ at 4 HPS and in all three knockout lines at 16 HPS. *ADSL*, lower in all three knockout lines at 16 HPS only. *ADSS2*, lower in all three knockout lines at both timepoints. *DPYD*, lower in *TP53*^−/−^ and *TP53*^−/−^/*PER2*^−/−^ at 4 HPS; at 16 HPS, higher in *PER2*^−/−^ and *TP53*^−/−^/*PER2*^−/−^ and lower in *TP53*^−/−^. *TK2*, higher in *PER2*^−/−^ and *TP53*^−/−^/*PER2*^−/−^ at both timepoints. (*C*-*E*) Time-course qPCR expression data of *RRM2* (*C*), *IMPDH2* (*D*) and *UPP1* (*E*) following the synchronization protocol in Fig. 1*B*. Each gene is presented as three stacked subplots, each comparing WT (grey) with one knockout line, *TP53*^−/−^ (orange, top), *PER2*^−/−^ (teal, middle), *TP53*^−/−^/*PER2*^−/−^ (purple, bottom). WT data are the same in the three subplots of a given gene. Relative expression is 2^−ΔCt^ normalized to *TBP*. Data are mean ± SD from 3 biological replicates. No statistical comparison was performed on these time courses. In *TP53*^−/−^/*PER2*^−/−^ cells, *UPP1* was lower than in WT at all time points. (*F*) Time-course qPCR expression data of *BMAL1* following the synchronization protocol in Fig. 1*B*, with all four genotypes on the same plot. Relative expression is 2^−ΔCt^ normalized to *TBP*; mean ± SD, n = 3 biological replicates. In WT, *BMAL1* was highest at 27 HPS. Abbreviations: HPS, hours post synchronization

*TP53*^−/−^ cells showed changes in both pyrimidine and purine gene expression relative to WT (Fig. 3A). In the pyrimidine pathway, carbamoyl-phosphate synthetase 2, aspartate transcarbamylase and dihydroorotase (*CAD*) was higher, whereas uridine monophosphate synthetase (*UMPS*) was lower at both time points (Fig. 3*B* and Fig. S4*C*). In the *de novo* purine pathway, adenylosuccinate synthase 2 (*ADSS2*) and adenylosuccinate lyase (*ADSL*) were expressed at lower levels, the latter at 16 HPS only (Fig. 3B), as were inosine monophosphate dehydrogenase 1 and 2 (*IMPDH1* and *IMPDH2*), while phosphoribosyl pyrophosphate amidotransferase (*PPAT*), which catalyzes the first committed step of de novo purine synthesis, was modestly elevated (Fig. S4*C*).

*PER2*^−/−^ cells showed a similar but less pronounced pattern, with *ADSS2* and *IMPDH2* reduced at both time points and *ADSL* reduced at 16 HPS only, and without the *PPAT* elevation seen in *TP53*^−/−^ cells (Fig. 3B and Fig. S4C). Two mitochondrial nucleotide metabolism enzymes, thymidine kinase 2 (*TK2*) and, to a smaller extent, adenylate kinase 2 (*AK2*), were elevated in *PER2*^−/−^ cells but not in *TP53*^−/−^ cells, suggesting partially distinct expression responses to PER2 versus p53 loss (Fig. 3*A* and *B*, and Fig. S4*C*). The *AK2* increase was not present in double knockout cells (Fig. S4*C*).

The double knockout combined features of both single knockout patterns with changes present in neither. Dihydropyrimidine dehydrogenase (*DPYD*), *TK1* and *TK2* partially mirrored the single knockout patterns, whereas uridine phosphorylase 1 (*UPP1*) was reduced at 4 HPS, a direction opposite to its elevation in both single knockouts (Fig. 3A and *B*, and Fig. S4C). Adenosine kinase (*ADK*) was modestly elevated at 4 HPS, opposite to its reduction in *TP53*^−/−^ cells and was unchanged in *PER2*^−/−^ cells (Fig. 3A and Fig. S4C).

Two enzymes required for the final steps of nucleotide synthesis were reduced in all three knockout lines at 16 HPS, thymidylate synthase (*TYMS*), which catalyzes the only de novo route from dUMP to dTMP, and nucleoside diphosphate kinase (*NME1*), which converts nucleoside diphosphates to triphosphates (Fig. 3B and Fig. S4C). *TYMS* was additionally reduced at 4 HPS in *PER2*^−/−^ cells, and *NME1* at 4 HPS in *TP53*^−/−^ cells (Fig. 3B and Fig. S4C).

As nucleotide metabolism gene expression varies through the cell cycle, and several of these genes have been reported to be under circadian regulation (11, 12), we performed a time-course qPCR analysis on synchronized cells, focusing on enzymes that were differentially expressed in Fig. 3*A* and have established roles in DNA replication.

In WT cells, ribonucleotide reductase regulatory subunit M2 (*RRM2*) expression was highest between 6 and 12 HPS and declined between 15 and 21 HPS, consistent with S phase entry and progression (41). RRM2 expression was altered in all knockout genotypes. *TP53*^−/−^ and double knockout cells showed higher *RRM2* than WT at 0 to 3 HPS (Fig. 3*C*) and at 4 HPS, with the double knockout remaining elevated at 16 HPS (Fig. S4*C*). *PER2*^−/−^ and double knockout cells showed elevated RRM2 between 15 and 21 HPS, coinciding with their prolonged S phase (Fig. 3*C*). *IMPDH2*, which catalyzes the rate limiting step of *de novo* guanine nucleotide synthesis, was lower than WT through most of the time course in all three knockout genotypes (Fig. 3*D*).

Loss of PER2 and loss of p53 produced distinct patterns of pyrimidine gene expression. *PER2*^−/−^ cells showed elevated *UPP1* from 6 to 18 HPS and elevated DPYD at 16 HPS, alongside reduced TYMS and UMPS, a combination consistent with a shift toward pyrimidine catabolism. *TP53*^−/−^ cells showed a different pattern, with DPYD and UMPS reduced at both timepoints and *TYMS* at 16 HPS, while *UPP1* was elevated at 4 HPS and reduced at 16 HPS (Fig. 3*B* and *E*, and S4*C*).

Double knockout cells combined features of both, mirroring *TP53*^−/−^ for *DPYD* at 4 HPS and *PER2*^−/−^ at 16 HPS, while *UPP1* was reduced approximately five-fold at 16 HPS, a magnitude not seen in either single knockout (Fig. 3*E* and Fig. S4*C*). *BMAL1* transcript levels in double knockout cells were comparable to WT at 4 HPS and reduced at 16 HPS (Fig. 3*F* and Fig. S4*D*). The *UPP1* deficit at 4 HPS therefore occurs without a corresponding change in *BMAL1* abundance. Together, these data are consistent with combined loss of PER2 and p53 producing a qualitatively distinct pattern of pyrimidine gene expression rather than an additive combination of the single knockout patterns.

Clock gene expression was itself altered in the knockout lines (Fig. S4*D*). *PER2* transcript was reduced in both PER2-null lines at both time points, and in WT cells was higher at 4 HPS than at 16 HPS, matching the protein time course (Fig. S2*A*). *CRY1* was lower than WT at 4 HPS in all three knockout lines. At 16 HPS, the BMAL1:CLOCK target genes *DBP* and *NR1D1* were elevated in both PER2-deficient lines, as was *PER1*, a pattern consistent with loss of PER2-mediated repression. *PER2* transcript was higher than WT at 16 HPS in *TP53*^−/−^ cells.

### dNTP pool imbalance is specific to the double knockout and precedes S phase onset

Differences in transcript abundance do not necessarily alter metabolite abundance, since compensatory pathway activity, post-translational regulation and substrate availability can preserve nucleotide homeostasis. To address this, we performed targeted metabolomics using two complementary platforms, GC-MS and LC-MS, to analyze the pyrimidine biosynthesis pathway (Fig. 4) and the purine biosynthesis pathway (Fig. 5) at 4 HPS, when the population is G1-enriched, and at 16 HPS, during active replication, in all four genotypes. This design separates pre-replicative metabolic change from replication-coupled pool depletion. As the double knockout showed the most severe cell cycle phenotype, the main figures in the text show the WT and double knockout comparison (Fig. 4 and 5), with all four genotypes displayed in Fig. S5.

**Fig. 4.**
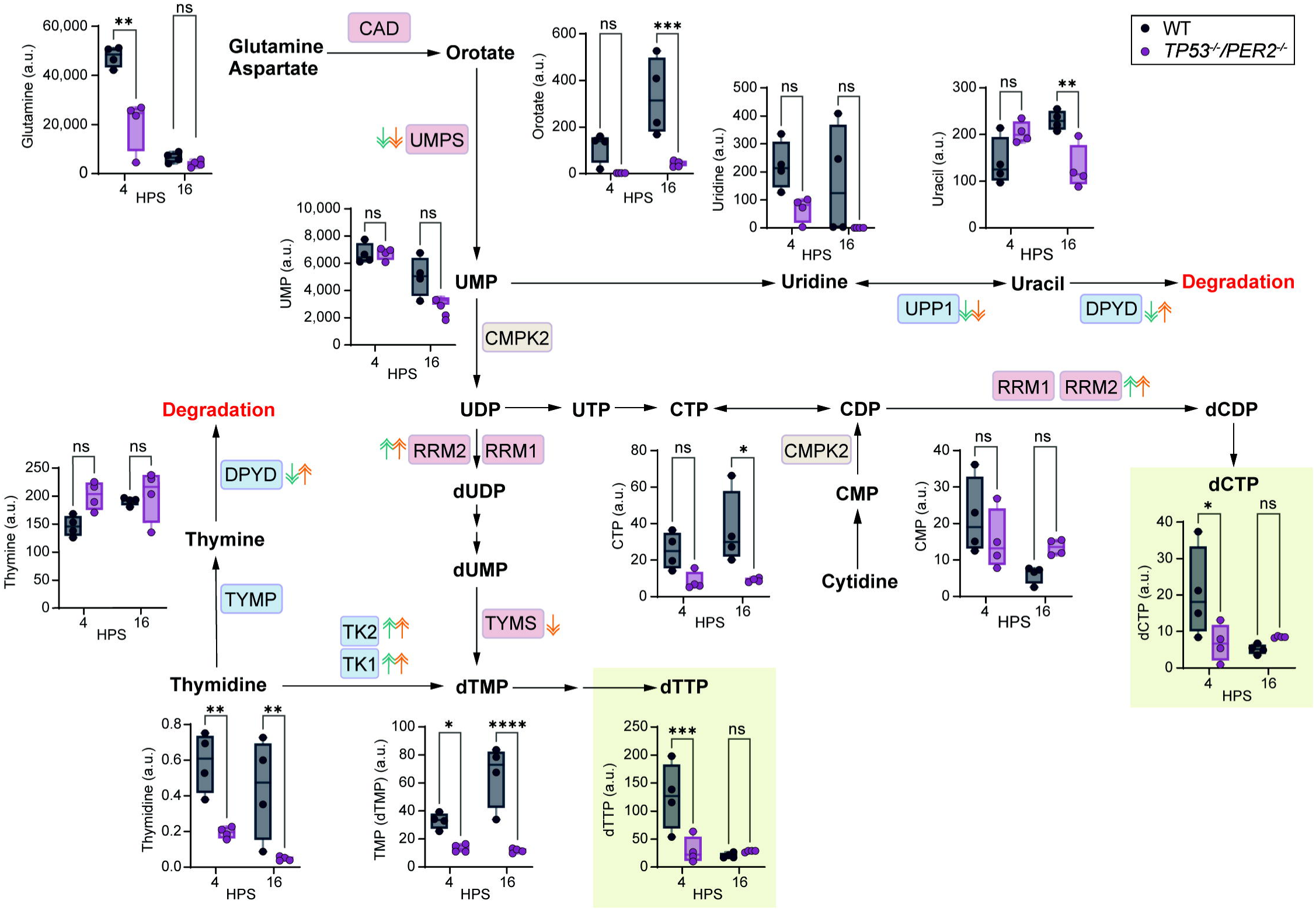
Combined loss of PER2 and p53 is associated with altered pyrimidine metabolite levels, most prominently in the thymidylate arm. Pathway diagram with box-and-whisker plots comparing respective metabolite levels in WT (grey) and *TP53*^−/−^*/PER2*^−/−^ (purple) cells at 4 HPS (G1-enriched population, PER2 protein peak) and 16 HPS (mid/late S phase, PER2 protein trough; Fig. S2*A*). Only these two genotypes are shown; data for all four genotypes are provided in Fig. S5*B*. Boxes show the median and 25^th^–75^th^ percentiles, whiskers show minimum and maximum, and individual points represent biological replicates (n=4 per genotype and time point). Metabolite abundance is given in arbitrary units (a.u.). Pale yellow shading marks the deoxyribonucleoside triphosphate end products of the pathway, dCTP and dTTP. Statistical analysis was performed on all four genotypes, two-way mixed-effects model with genotype and time as factors and WT as the reference group at each time point, followed by Dunnett’s multiple comparisons test; only WT versus *TP53*^−/−^*/PER2*^−/−^ comparisons are shown. ns, not significant; * p < 0.05; ** p < 0.01; *** p < 0.001; **** p < 0.0001. Samples are independent and not matched; therefore no sphericity correction applies. *De novo* (pink), salvage or catabolic (blue), and interconversion (cream) enzymes assessed by qPCR in Fig. 3 are indicated next to the respective reactions. Arrows next to enzyme names indicate that the transcript level differed significantly between WT and *TP53*^−/−^/*PER2*^−/−^ at 4 HPS (green) or 16 HPS (orange), with the arrow direction indicating higher or lower expression (data from Fig. 3*A* and S4*C*). Where two enzyme names are shown together, the arrows refer to the adjacent name. Arrows denote transcript changes and are not a measure of enzyme activity or protein abundance. Glutamine is plotted in Fig. 4 and 5 from the same measurements. Abbreviations: HPS, hours post synchronization; TMP, thymidine monophosphate.

**Fig. 5.**
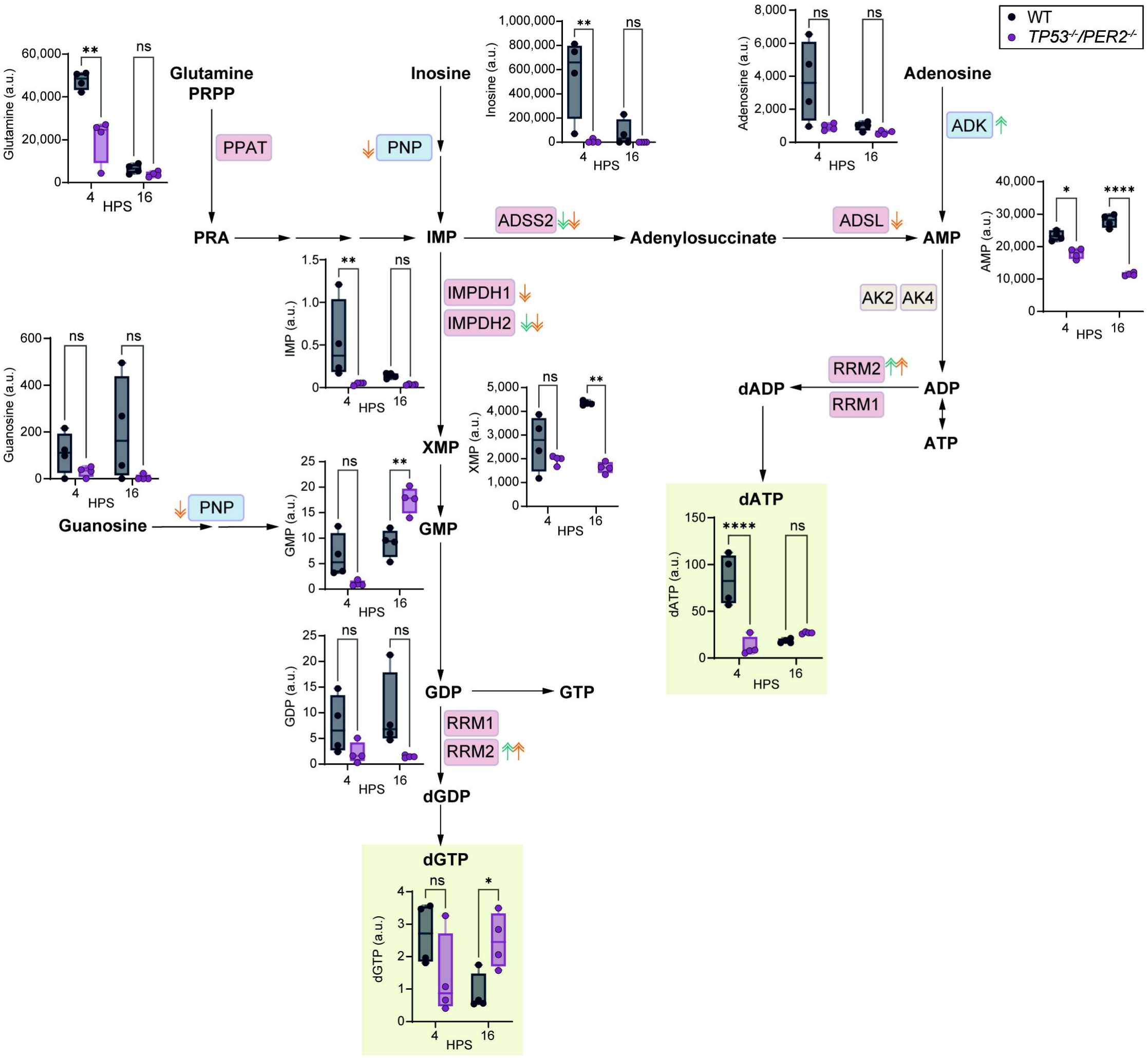
Combined loss of PER2 and p53 is associated with altered purine metabolite levels, with dATP reduced prior to S phase onset. Pathway diagram with box-and-whisker plots comparing respective metabolite levels in WT (grey) and *TP53*^−/−^/*PER2*^−/−^ (purple) cells at 4 HPS (G1-enriched population, PER2 protein peak) and 16 HPS (mid/late S phase, PER2 protein trough; Fig. S2*A*). Only these two genotypes are shown; data for all four genotypes are provided in Fig. S5*A*. Boxes show the median and 25^th^–75^th^ percentiles, whiskers show minimum and maximum, and individual points represent biological replicates (n = 4 per genotype and time point). Metabolite abundance is given in arbitrary units (a.u.). Pale yellow shading marks the deoxyribonucleoside triphosphate end products of the pathway, dATP and dGTP. Statistical analysis was performed on all four genotypes, two-way mixed-effects model with genotype and time as factors and WT as the reference group at each time point, followed by Dunnett’s multiple comparisons test; only WT versus *TP53*^−/−^*/PER2*^−/−^ comparisons are shown. ns, not significant; * p < 0.05; ** p < 0.01; *** p < 0.001; **** p < 0.0001. Samples are independent and not matched; therefore, no sphericity correction applies. *De novo* (pink), salvage (blue), and interconversion (cream) enzymes assessed by qPCR in Fig. 3 are indicated next to the respective reactions. Arrows next to enzyme names indicate that the transcript level differed significantly between WT and *TP53*^−/−^/*PER2*^−/−^ at 4 HPS (green) or 16 HPS (orange), with the arrow direction indicating higher or lower expression (data from Fig. 3*A* and S4*C*). Where two enzyme names are shown together, the arrows refer to the adjacent name. Arrows denote transcript changes and are not a measure of enzyme activity or protein abundance. Glutamine is plotted in Fig. 4 and 5 from the same measurements. Abbreviations, PRA, 5-phosphoribosylamine; PRPP, phosphoribosyl pyrophosphate.

One of the most prominent metabolomic signatures was a reduction in the pools of deoxyribonucleoside triphosphates (dNTPs), the substrates required for DNA synthesis. dNTP pools need to be sufficiently abundant and properly balanced for origins to fire and for forks to progress through S phase. At 4 HPS, dATP, dTTP, and dCTP were reduced relative to WT by approximately 9-fold (median 82.4 versus 8.8 a.u.), 6-fold (126.9 versus 22.3 a.u.) and 3-fold (18.1 versus 6.7 a.u.), indicating that these cells enter replication with reduced pools (Fig. 4 and 5). At 16 HPS, dGTP was elevated approximately four-fold (median 0.6 versus 2.5 a.u.) while the remaining dNTPs were comparable to WT, describing an asymmetric imbalance rather than uniform depletion (Fig. 4 and 5). Neither single knockout showed a significant dNTP change at either time point (Fig. S5), placing the imbalance in the double knockout alone. In WT and in both single knockouts, dATP and dTTP were 2- to 7-fold lower at 16 HPS than at 4 HPS, a pattern consistent with a pool established before S phase and drawn down during replication. In double knockout cells, which entered S phase without that reserve, the pools did not decline, and by 16 HPS all four genotypes had comparable levels. The genotype difference is therefore confined to the supply available at replication onset. *RRM2*, the regulated subunit of the enzyme that reduces ribonucleotides to deoxyribonucleotides, was elevated rather than reduced in double knockout cells at 4 HPS (Fig. S4*C*). Reduced expression at this step therefore does not account for the dNTP deficit.

In the pyrimidine pathway, thymidine and TMP were reduced at both time points while UMP and uridine were not significantly different from WT (Fig. 4), pointing toward a bottleneck in the thymidylate arm rather than a general pyrimidine deficit. TMP was also reduced at 16 HPS in both single knockouts (Fig. S5), matching the reduced TYMS expression in all three knockout lines at the same time point (Fig. 3B). Orotic acid and uracil were also reduced at 16 HPS (Fig. 4). Analysis of the purine synthesis pathway showed that, at 4 HPS, glutamine, IMP and AMP were reduced in double knockout cells, consistent with reduced *de novo* purine synthesis before the bulk of cells enter S phase. Inosine, which interconverts to IMP, was reduced in parallel, whereas adenosine and guanosine were unchanged (Fig. 5). At 16 HPS, AMP remained reduced, CTP and XMP were reduced and GMP was elevated (Fig. 4 and 5).

Single knockout cells showed a more limited metabolic change. *PER2*^−/−^ cells showed selective purine deregulation, with glutamine and IMP reduced at 4 HPS and the guanine arm intermediates not significantly altered. Glutamine at 16 HPS was comparable to WT while AMP remained reduced, consistent with reduced flux through the AMP branch and with the lower *ADSS2* and *ADSL* expression shown in Fig. 3B. During S phase, TMP and UMP were reduced, without a corresponding change in dNTP levels (Fig. S5). *TP53*^−/−^ cells showed reduced glutamine and IMP at 4 HPS, as in *PER2*^−/−^ cells. During S phase, purine depletion was broader in *TP53*^−/−^ cells, with AMP, XMP, and GMP all reduced at 16 HPS, indicating changes in both the adenine and guanine arms. In the pyrimidine pathway, thymidine was reduced at both time points, whereas thymine was elevated at 4 HPS and reduced at 16 HPS, with orotic acid, UMP, CTP, and TMP reduced during S phase, consistent with reduced *de novo* pyrimidine synthesis during replication (Fig. S5). Changes in pathway intermediates occurred in all three knockout genotypes. A significant change in the dNTP pools themselves was detected only after combined loss of PER2 and p53, and the reductions in dATP, dTTP, and dCTP were already present at 4 HPS.

### Single-cell imaging resolves S and G2/M elongation and increased multinucleation in double knockout cells

Population-level measurements of cell cycle timing cannot distinguish actively cycling cells from stressed or aberrant subpopulations, and G2 phase duration cannot be resolved from DNA content data. To address both limitations, we introduced the PIP-FUCCI reporter into all four genotypes and performed time-lapse imaging of asynchronously growing cells (Fig. 6*A*).

**Fig. 6.**
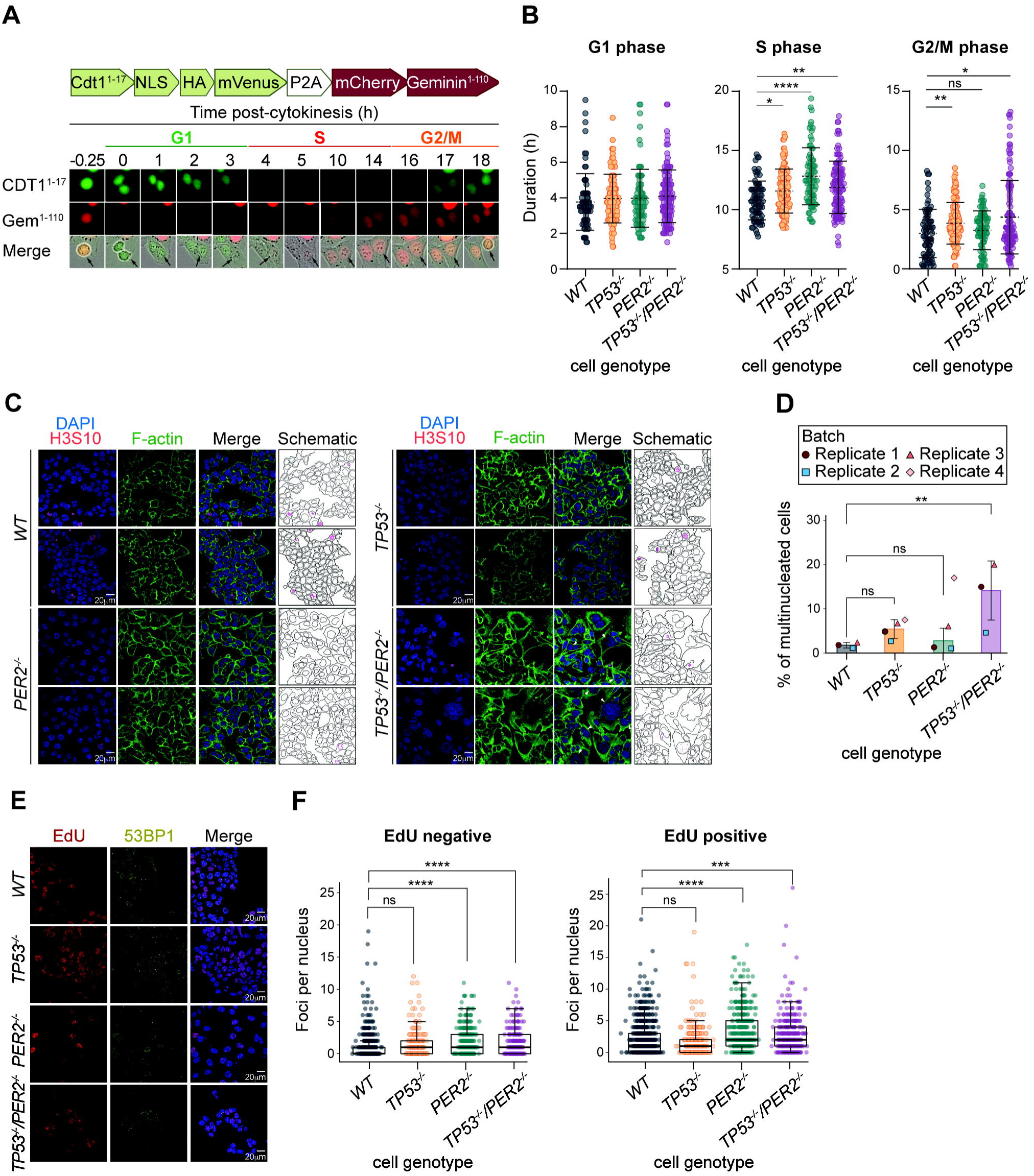
Single-cell imaging assigns S-phase and G2/M elongation to different genotypes, with multinucleation increased in the double knockout and 53BP1 foci increased in PER2-deficient cells. (*A*) Schematic of the PIP-FUCCI reporter (Cdt1^1–17^–NLS–HA–mVenus–P2A–mCherry–Geminin^1–110^), and representative images of reporter expression through the cell cycle in a WT HCT116 cell. Top, green channel (CDT1^1-17^-mVenus); middle, red channel (mCherry-Geminin^1-110^); bottom, merge of both channels with brightfield. Time points are given as hours post cytokinesis and are not evenly spaced. Colored bars above the images indicate the assigned cell cycle phase. Arrows mark the tracked cell. (*B*) Duration of G1, S, and G2/M phases measured by single-cell tracking of asynchronously growing cells (WT, n = 74; *TP53*^−/−^, n = 111; *PER2*^−/−^, n = 76; *TP53*^−/−^/*PER2*^−/−^, n = 121, where n is the number of individual cells). Each point is one cell; the horizontal line and error bars show median and IQR. G2/M duration was measured from the S/G2 transition to division and includes mitosis. Only cells that completed a full division and passed quality control were included (see Methods). Statistical analysis, Kruskal-Wallis test with Dunn’s post-hoc comparisons against WT. ns, not significant. G1 phase, no significant difference (p= 0.251); no significance annotations are shown on that panel. S phase (p < 0.0001); WT vs *TP53*^−/−^, * p = 0.0264; WT vs *PER2*^−/−^ **** p <0.0001, WT vs *TP53*^−/−^/*PER2*^−/−^ **p = 0.001. G2/M phase (p = 0.0092), WT vs *TP53*^−/−^, **p = 0.0056; WT vs *PER2*^−/−^ ns, WT vs *TP53*^−/−^/*PER2*^−/−^ *p = 0.0174. Of *TP53*^−/−^/*PER2*^−/−^ cells, 21% exceed the 95^th^ percentile of WT G2/M duration (6.9 h). (*C*) Representative images of WT and *PER2*^−/−^ (*left*) and *TP53*^−/−^and *TP53*^−/−^/*PER2*^−/−^ (*right*) cells. Four columns are shown per genotype. First, DAPI (blue) overlaid with phospho-histone H3(Ser10) (magenta, labeled H3S10), used to identify and exclude mitotic cells from scoring. Second, F-actin (green, phalloidin). Third, the merge. Fourth, a schematic tracing of the adjacent merge image, in which the F-actin cell boundaries and the DAPI nuclear outlines are drawn as black contours, so that nuclei sharing a single cell boundary can be identified directly. Two fields are shown per genotype. Scale bars, 20 µm. Quantification of multinucleation is shown in (*D*). (*D*) Percentage of multinucleated cells as a fraction of total cells in the four genotypes. Cells were scored as multinucleated when DAPI staining showed two or more nuclei within a single F-actin-defined cell boundary. As touching or overlapping nuclei could not be reliably distinguished from a single multilobed nucleus, cells showing either appearance were scored as multinucleated. Mitotic (H3S10-positive) cells were excluded. Total cells scored were WT, 1444 (3 replicates); *TP53*^−/−^, 1642 (4 replicates); *PER2*^−/−^, 1926 (3 replicates); *TP53*^−/−^/*PER2*^−/−^, 749 (4 replicates). Bars are colored by genotype and show the genotype mean among replicates; error bars are SD among replicates. Points show the mean multinucleation percentage per biological replicate, shaped by replicate as indicated in the key. One-way ANOVA among all four genotypes, p = 0.0081. Dunnett’s post hoc, WT versus *TP53*^−/−^/*PER2*^−/−^ ** p = 0.0065; WT versus *TP53*^−/−^ ns; WT versus *PER2*^−/−^ ns. (*E*) Representative images of WT, *TP53*^−/−^, *PER2*^−/−^ and *TP53*^−/−^/*PER2*^−/−^ cells pulse-labeled with EdU (red) and immunostained for 53BP1 (yellow), with DAPI (blue) shown in the merge. Scale bars, 20 µm. (*F*) 53BP1 foci per nucleus in EdU-negative (left) and EdU-positive (right) subpopulations. EdU-negative, WT n=565; *TP53*^−/−^ n=343; *PER2*^−/−^ n=383; *TP53*^−/−^/*PER2*^−/−^ n=210. EdU-positive, WT n=798; *TP53*^−/−^ n=374; *PER2*^−/−^ n=409; *TP53*^−/−^/*PER2*^−/−^ n=393 nuclei. Boxes show median and interquartile range; whiskers are 1.5 x IQR; individual nuclei are shown as jittered points. Kruskal-Wallis test among all four genotypes (EdU-negative, p = 2.27×10^−17^; EdU-positive, p = 1.31×10^−28^), with Dunn’s post-hoc test (Bonferroni-corrected) for all pairwise comparisons. Comparisons against WT are shown. EdU-negative, *TP53*^−/−^ ns (p=0.741); *PER2*^−/−^ ****; *TP53*^−/−^/*PER2*^−/−^ ****. EdU-positive, *TP53*^−/−^ ns (p=0.0535); *PER2*^−/−^ ****; *TP53*^−/−^/*PER2*^−/−^ ***. Full pairwise results provided in Table S1. Abbreviations: IQR, interquartile range.

Only cells completing a full division were included in this analysis. Single-cell tracking confirmed S phase elongation in all three knockout lines, with *PER2*^−/−^ cells showing the longest S phase (median [IQR]: WT 10.75 h [9.50–11.75]; *TP53*^−/−^ 11.50 h [10.25–12.75]; *PER2*^−/−^ 12.50 h [11.00–14.25]; *TP53*^−/−^*/PER2*^−/−^ 11.75 h [10.13–13.25]; Fig. 6*B*). G2/M duration, which could not be assessed at the population level, was significantly longer in *TP53*^−/−^ and double knockout cells (median [IQR]: WT 2.75 h [1.25–4.25]; *TP53*^−/−^ 3.75 h [2.50–4.75]; *PER2*^−/−^ 3.25 h [2.25–4.50]; *TP53*^−/−^*/PER2*^−/−^ 3.25 h [2.25–6.13]; Fig. 6*B*). Despite comparable median in *PER2*^−/−^ and *TP53*^−/−^*/PER2*^−/−^, only the double knockout reached significance. Its distribution is wider and extends to durations not reached in the other genotypes, with 21% of *TP53*^−/−^/*PER2*^−/−^ cells exceeding the 95th percentile of WT G2/M duration (6.9 h, Fig. 6*B*). The interval spans the S/G2 transition to division, and the tail therefore reflects the combined duration of G2 and mitosis. G1 phase duration did not differ significantly from WT in any knockout line (Fig. 6*B*). S phase was therefore longer in all three knockout lines, whereas G2/M elongation reached significance only in the two p53-null lines, indicating that the two extensions have different genetic dependencies.

CDT1^1−17^ re-accumulation in G2 was undetectable in 40% of WT and 53% of *PER2*^−/−^ cells, compared with 14% of *TP53*^−/−^ and 13% of *TP53*^−/−^*/PER2*^−/−^ cells (Fig. S6*A*). In WT and *PER2*^−/−^ cells, absence of a detectable signal was associated with a shorter total cell cycle duration than in cells with a detectable signal (median 15.75 h versus 16.88 h for WT, p = 0.002; 17.50 h versus 20.00 h for *PER2*^−/−^, p < 0.0001). The same comparison did not reach significance in *TP53*^−/−^ (18.00 h versus 19.50 h, p = 0.064) or *TP53*^−/−^*/PER2*^−/−^ cells (19.50 h versus 20.00 h, p = 1.000) (Fig. S6*B*). In *TP53*^−/−^ cells the median difference is comparable to that in WT and only 19 cells lack a detectable signal, and the absence of significance is therefore not evidence that the association is absent in that line. This pattern is consistent with the short half-life of CDT1 in G2 (36), as in fast-cycling cells G2 may be too brief for the reporter to reach detectable levels before division.

Cells without a detectable G2 CDT1^1−17^ signal cannot be assigned an S/G2 boundary and are therefore absent from the phase durations reported in Fig. 6*B*. As this fraction differs between genotypes, the populations contributing to Fig. 6*B* are enriched for slower-cycling cells to different degrees. Two consequences follow. First, the S and G2/M elongation measured in *TP53*^−/−^ and *TP53*^−/−^*/PER2*^−/−^ cells relative to WT is likely an underestimate. Second, the longest S phase by single-cell tracking is observed in *PER2*^−/−^ cells (Fig. 6*B*) while the longest S phase by population EdU/BrdU labeling is observed in the double knockout (Fig. 2*A*), and this differential enrichment offers a plausible account of the discrepancy. Cells lacking a detectable signal had a longer median cycle duration in *PER2*^−/−^ than in WT (17.50 h versus 15.75 h; Fig. S6*B*), consistent with the fastest-cycling *PER2*^−/−^ cells remaining slower than their WT counterparts, although this between-genotype comparison was not tested.

Beyond cell cycle timing, double knockout cells showed a distinct division phenotype. Time-lapse imaging identified multinucleated cells in which nuclear division occurred repeatedly without cytokinesis, while the PIP-FUCCI reporter continued to oscillate, indicating continued cell cycle progression without completed division (Movies S1 and S2). Cells were co-stained for DNA (DAPI), for F-actin to define cell boundaries, and for phospho-histone H3(Ser10) to identify and exclude mitotic cells, which transiently contain separated chromatin masses within a single cell boundary. Schematic representations generated from the merged images are shown alongside to aid identification of multinucleated cells (Fig. 6*C*). Multinucleated cells were rare in WT (1.8 ± 0.6%) and substantially more frequent in double knockout cells (14.1% ± 6.7%; one-way ANOVA p = 0.0081, Dunnett’s post-hoc p = 0.0065), while neither single knockout differed significantly from WT (*TP53*^−/−^ 5.5 ± 2.1%; *PER2*^−/−^ 2.8 ± 2.8%) (Fig. 6*C* and 6*D*). Fixed-image scoring followed the criteria in the Fig. 6*D* legend and identifies failure of normal diploid mononucleated division, an outcome that can arise through cytokinesis failure, cell fusion, mitotic slippage or endoreplication. The time-lapse recordings show the first of these directly, although how much it contributes to the scored population is not established. PER2 loss has been linked to multinucleation through impaired Mkp1-p42/p44 signaling in hepatocytes (42), and we therefore examined p42/p44 (ERK2/ERK1) through the synchronized time course (Fig. S7*A*–*D*). Total p42/p44 was detected at all timepoints in all four genotypes (Fig. S7*E*). Phospho-p42/p44(Thr202/Tyr204) rose in WT cells at 24 and 27 HPS, to 1.7- and 2.4-fold its 0 HPS value, with no comparable increase in any knockout line (Fig. S7*F*).

53BP1 accumulates at sites of DNA damage and at under-replicated regions that are carried through mitosis and sequestered in nuclear bodies during the following G1 (43, 44). To ask whether such lesions persist into daughter cells, we examined 53BP1 foci in asynchronously growing cells labeled with EdU to identify actively replicating nuclei (Fig. 6*E*). In the EdU-negative subpopulation, which contains G1 and G2 cells, most WT cells had no detectable 53BP1 foci (median 0, IQR 0 to 1, n = 565 nuclei) and *TP53*^−/−^ cells did not differ from WT (median 1, IQR 0 to 2, n = 343 nuclei; p = 0.74). *PER2*^−/−^ and *TP53*^−/−^*/PER2*^−/−^ cells both showed significantly higher foci counts per nucleus (median 1, IQR 0 to 3, n = 383 and 210 nuclei, respectively; Kruskal-Wallis with Dunn’s multiple comparisons test (Bonferroni-adjusted), p = 1.10 × 10^−12^ and 1.48 × 10^−10^; Fig. 6*F*, left panel). This is consistent with cells that experience impaired replication carrying more unresolved lesions into the next cycle. S phase is also elongated in *TP53*^−/−^ cells without a corresponding increase in 53BP1 foci, and elongation alone is therefore unlikely to account for the pattern.

In actively replicating (EdU-positive) cells, foci count is more likely to reflect ongoing rather than inherited stress. Both PER2-deficient lines carried more foci per nucleus (*PER2*^−/−^ median 2, IQR 1–5; *TP53*^−/−^*/PER2*^−/−^ median 2, IQR 1–4, n=409 and 393 nuclei, respectively) than WT and *TP53*^−/−^ cells, which did not differ from each other (median 1, IQR 0–3 and 0–2 respectively; n=798 and 374 nuclei, respectively, p = 0.0535). The partition by *PER2* status rather than *TP53* status therefore holds in both subpopulations. p53 loss has been reported to impair 53BP1 recruitment after irradiation-induced damage in HCT116 cells (45), and foci counts in *TP53*^−/−^ and *TP53*^−/−^*/PER2*^−/−^ cells may therefore underestimate the level of replication stress (Fig. 6*F*).

Together, single-cell tracking indicates that the S and G2/M extension in double knockout cells is a property of individual cells rather than an artifact of population averaging, and that the two extensions have different genetic dependencies. Multinucleation was more frequent in double knockout cultures, and some multinucleated cells continued to cycle, with repeated nuclear division in the absence of cytokinesis, rather than arresting. Elevated 53BP1 foci in both *PER2*-deficient lines, in replicating and non-replicating nuclei alike, are consistent with lesions accumulating during replication and being carried into the following cycle.

## Discussion

Circadian disruption is epidemiologically associated with cancer risk, and PER2 in particular is downregulated in breast, non-small cell lung, gastric, oral squamous cell, colon adenocarcinoma and hepatocellular carcinoma, where its reduced expression correlates with tumor stage and worse prognosis (19-22, 46-49). Whether that association is causal has been addressed in mouse models, where clock disruption accelerates tumorigenesis in animals already carrying driver mutations (24–26). As these experiments use sensitized backgrounds, they establish the clock as a modifier of tumor progression without testing whether clock disruption can initiate tumorigenesis. What the clock modifies has remained the open question, and it has been approached almost entirely through temporal gating, the proposal that clock output times cell cycle transitions. We took a different entry point. Nucleotide metabolism is under circadian control (11, 50) and is a near-universal dependency of proliferating cells (10). If the clock contributes to provisioning replication, that contribution may be sustained by other regulators and become apparent only when one of them is also lost. p53, another modulator of nucleotide metabolism, interacts physically with PER2 to modulate p53 stability and transcriptional activity, as we have previously shown (17, 18). TP53 is frequently mutated in colon adenocarcinoma (23), and PER2 expression is reduced in the same tumor type (21). The isogenic HCT116 series permits controlled loss of each partner in that setting. In the present study, combined *PER2* and *TP53* loss produced a state that neither single loss reproduces. Doubling time integrates every step of the cycle, and its extension is equally compatible with impaired growth signaling, a delayed restriction point, or slower execution of an individual phase (Fig. 1*A*). G1 duration and the timing of S phase entry are unchanged in all three knockout lines (Fig. 1*C*, 6*B* and S2*E*), which places the defect after commitment to replication rather than at entry into it. Double knockout cells showed reduced dATP, dTTP, and dCTP before the majority of cells entered S phase, sustained checkpoint and DNA damage markers throughout replication, extended S and G2/M, and became multinucleated at increased frequency. We propose that PER2 and p53 jointly maintain the metabolic conditions that support S phase progression.

The checkpoint signature distinguishes between two kinds of replication problem. ATR–CHK1 and ATM–CHK2 respond preferentially to single-stranded DNA at stalled forks and to double-strand breaks respectively (51, 52), and double knockout cells engage the first without the second. CHK1 phosphorylation rises earlier than in WT and is maintained as a broad plateau rather than the sharp pulse that peaks at 9 HPS and resolves (Fig. 2*C* and S3*C*), γH2AX accumulates progressively rather than in a discrete wave (Fig. 2*E* and S3*C*), and CHK2 phosphorylation is undetectable at every timepoint (Fig. 2*B*). This pattern is more consistent with a low-grade impediment to fork progression than with a discrete lesion requiring repair. Nucleotide depletion produces replication stress of this kind, without detectable double-strand break formation (9), which directs attention to nucleotide supply.

Depleted nucleotide pools slow replication forks, and deregulated replication initiation in turn consumes nucleotides (53). A measurement taken during replication cannot therefore establish which precedes which, and the timing of the sample relative to S phase entry becomes the discriminating variable. Three independent measures place the 4 HPS sample before the bulk of cells enter S phase, namely DNA content (Fig. 1C), CDT1 and Geminin dynamics (Fig. 2C), and the coincident decline of CYCLIN E1 and p21 (Fig. S2*E*). Double knockout cells therefore enter S phase with pools already reduced (Fig. 4, 5 and S5), and a deficit measured before most of the population has begun replicating cannot be a consequence of that replication. A pre-replicative shortfall of this kind has established consequences. In budding yeast, dNTP levels constrain fork elongation, and falling below a threshold slows forks and activates the replication checkpoint (7). In primary mammalian cells, loss of an upstream cell cycle regulator lowers dNTP pools, slows forks and causes breakage that exogenous nucleotides reverse (54). The same axis operates *in vivo*, where hepatic clock disruption impairs nucleotide supply and elicits replication stress that limits liver regeneration (55). The ordering observed here, together with these precedents, positions the deficit upstream of the replication defect rather than among its consequences, and makes nucleotide provisioning the most direct candidate for the step at which PER2 and p53 act jointly.

*TP53*^−/−^ cells raise *PPAT*, the first committed step of *de novo* purine synthesis, against reduced expression of downstream enzymes, and they sustain CHK1 signaling through G1 and S phase (Fig. 2*C*, 3*A*, S3*C* and S4*C*), consistent with the ATR and CHK1 dependence of p53-deficient cells (56, 57). *PER2*^−/−^ cells show no change in *PPAT* and instead sustain RRM2 through their prolonged S phase (Fig. 3*C*). *RRM2* is the regulated subunit of ribonucleotide reductase and limits dNTP production (58), and ATR coordinates its accumulation with origin firing (59). Each single mutant therefore reaches normal pools by a different route, which is the expected signature of redundancy at the level of the pathway rather than of the phenotype. *PPAT* is itself a clock-coactivated BMAL1 target (60), placing it where clock and p53 inputs meet, and the induction seen in *TP53*^−/−^ cells is absent when PER2 is also lost (Fig. 3A and S4C).

Immunoblots of synchronized double knockout populations showed CDT1 failing to reaccumulate while Geminin declined (Fig. 2*B* and 2*C*), a pattern that reads as a uniform failure to license the next cycle. Most double knockout cells that complete a division do accumulate CDT1 during G2 (Fig. S6*A*). The population signal therefore reflects a subpopulation that never divides rather than a defect shared by all cells, provided the non-dividing fraction is comparable in synchronized and asynchronous cultures. However, a second explanation cannot be excluded. CDT1 degradation depends on DNA-loaded PCNA (61), and PCNA retained at stalled forks would sustain CDT1 degradation in cells that are cycling normally in other respects. On that account the low population signal would reflect continued degradation in dividing cells rather than the presence of cells that never divide. The second reading concerns which protein governs which interval. G2/M extension is confined to the p53-null genotypes while G1 is unaffected in all four (Fig. 6*B*), consistent with PER2 acting on progression through replication and p53 on its resolution (62). That an isogenic population diverges in these ways matters beyond the measurement itself, since tumors evolve through selection among cells differing in replication fitness (63, 64), and a defect carried by a subpopulation is the substrate such selection acts on.

Replication stress acquires lasting consequences when the cells that sustain it continue to divide. Lesions carried into mitosis promote chromosome mis-segregation and tetraploidy (27), cells with supernumerary nuclei and centrosomes are themselves prone to mis-segregation at the next division (65), and a p53-dependent barrier normally restricts proliferation of the cells that result (28). Double knockout cells combine both elements, sustaining replication stress through S phase and lacking the barrier, and multinucleated cells are more frequent in these cultures and continue to cycle rather than arresting (Fig. 6*C* and *D*, Movies S1 and S2). The scoring detects failure of normal diploid mononucleated division without distinguishing cytokinesis failure from cell fusion, mitotic slippage or endoreplication, although the recordings show the first of these directly. PER2 loss alone has been reported to drive multinucleation through impaired Mkp1-p42/p44 signaling in hepatocytes (42), but the late rise of phospho-p42/p44 (Thr202/Tyr204) was absent in all knockouts lines (Fig. S7*F*). Multinucleation in this setting therefore appears to arise other than through that pathway.

A multinucleated cell that continues to divide is one origin of whole-genome doubling, which, inferred from clonal copy-number profiles, occurs in approximately one third of human tumors (29, 66). Cytokinesis failure is one route to it, producing binucleated cells with tetraploid content in the first instance. What makes nucleotide supply a plausible upstream determinant is that the same consequence follows when supply is reduced by mechanistically distinct perturbations. In chromosomally unstable colorectal cancer cells, impaired fork progression generates structural abnormalities and segregation errors that nucleoside supplementation reduces (67), and reduced folate, which lowers nucleotide supply without a genetic lesion, has comparable effects (68). The consequence therefore tracks the level of supply rather than the route by which it is lowered, and combined PER2 and p53 loss is a route not previously described. That lesions persist into the following cycle is supported by the 53BP1 data (Fig. 6*E* and *F*). Both PER2-deficient lines showed elevated foci per nucleus relative to WT, including in non-replicating nuclei (Fig. 6F and Table S1), consistent with under-replicated regions inherited from the preceding cycle. Loss of p53 alone did not produce this elevation, and the counts therefore track PER2 status rather than p53 status. Since p53 loss impairs 53BP1 recruitment (45), the elevation in the double knockout is observed against a reduced capacity to form foci, and its counts underestimate the lesion burden.

The alternative to a metabolic account is the gating model, and WEE1 is the connector it has rested on since it was described in regenerating liver responding to partial hepatectomy (69). Sustained inhibitory phosphorylation of CDK1 at Tyr15 in double knockout cells would implicate WEE1 as the responsible kinase (70). CDK1 and WEE1 inactivate one another, and CDK1-dependent phosphorylation of WEE1 primes its degradation at the G2/M transition (71, 72), and sustained CDK1 inhibition should therefore slow WEE1 turnover. WEE1 instead declines at least as rapidly in double knockout cells as in WT (Fig. S2*F* and *G*), which argues against elevated WEE1 signaling as the cause of the extended G2/M and points to a delay originating earlier, during replication. WEE1 abundance is not a direct measure of its activity, and gating was described in cells responding to a regenerative stimulus, which ours were not. The distinction between gating and metabolic control is in any case less sharp than it appears, since WEE1 restrains replication as well as mitotic entry, and its inhibition slows forks by driving excess origin firing that depletes nucleotides (53).

How PER2 loss reaches nucleotide biosynthetic capacity is not established. Transcriptional control through clock-controlled elements is the obvious candidate, since BMAL1 drives expression of pyrimidine pathway enzymes including *UMPS* in colorectal cancer cells (12), and circadian expression of *DHODH, PAICS* and *PPAT* has been reported in neuroblastoma (13). The simplest version of that route, in which clock output reaches nucleotide genes through BMAL1 abundance, is not supported here. *UPP1* approximately doubles between G1 and S phase in WT cells, an induction absent in p53-null and double knockout cells and reaching its highest S-phase level in PER2-null cells, while *BMAL1* transcript abundance tracks that pattern only in the two p53-null lines, where both are reduced in S phase (Fig. 3*E* and *F*, S4*C* and *D*). The induction therefore follows p53 status rather than PER2 status, and any clock-transcriptional contribution to it would act downstream of BMAL1 abundance rather than through it. A post-translational route is equally available, as cytosolic CLOCK acetylates PRPS1 and PRPS2 to promote *de novo* nucleotide synthesis independently of its transcriptional function (73). Either mechanism could operate through PER2 alone or through the PER2:p53 complex we described previously (17). Candidate effectors exist, since PER2 associates with IMPDH2 and proteomic datasets identify SAMHD1 (74, 75), an enzyme central to dNTP pool maintenance and recurrently mutated in colorectal cancer (76, 77).

Taken together, these observations support a model in which PER2 and p53 sustain a metabolic state permissive for replication rather than gating cell cycle transitions. Directly supported are the pre-replicative dNTP deficit and its restriction to combined loss (Fig. 4, 5 and S5), the extension of S and G2/M in individual cells (Fig. 6*B*), the increased frequency of multinucleation (Fig. 6*D*), and the distinct compensatory signatures of the two single knockouts (Fig. 3 and S4). The causal role of the deficit follows from its appearance before replication begins, and the redundancy interpretation from the failure of either single loss to reproduce it. The broader implication is that clock disruption may act on proliferation as a metabolic modifier whose consequences surface when a second safeguard is absent, which would reconcile two observations not readily explained by a classical tumor suppressor role for PER2. *PER2* undergoes recurrent hemizygous rather than biallelic loss in multiple tumor types (78, 79), and intestinal *Bmal1* disruption accelerates Apc loss of heterozygosity specifically in *Apc*^+/−^ animals (25). Our data speak to the first of these patterns. Disruption of a single *PER2* allele on a *TP53*-null background lengthens doubling time relative to wild type, and complete loss lengthens it further (Fig. S1*C*), a graded relationship consistent with PER2 contributing in proportion to its abundance rather than requiring biallelic inactivation. A modifier whose contribution is graded and conditional on p53 status fits both patterns better than a gene whose loss is itself transforming. Tumors combining p53 mutation with reduced PER2 would on this model sustain elevated baseline replication stress (16), and show heightened sensitivity to agents that further restrict nucleotide supply, which awaits clinical validation.

## Materials and Methods

### Cell lines and culture

HCT116 cells were obtained from the American Type Culture Collection (ATCC). HCT116 *TP53*^−/−^ cells were purchased from the GRCF Biorepository and Cell Center (Johns Hopkins School of Medicine). HCT116 *PER2*^−/−^ and *TP53*^−/−^*PER2*^−/−^ cells were generated *in-house* as described below. HCT116 cells were cultured in McCoy’s 5A medium (ATCC) supplemented with 10% fetal bovine serum (FBS, R&D Systems), 50 U/mL penicillin and 50 µg /ml streptomycin (Gibco), and 5 µg /ml Plasmocin^™^ Prophylactic (InvivoGen), hereafter growth medium. HEK293T cells (ATCC) were cultured in DMEM supplemented with 10% (v/v) FBS (R&D Systems), 50 U/ml penicillin, 50 µg /ml streptomycin, and 5 µg /mL Plasmocin^™^ Prophylactic. NIH3T3 cells and NIH3T3 *Trp53*^−/−^ and *Per2*^−/−^ cells (Fig. S1*B*) were generated as described in DOI: 10.64898/2026.04.20.719725. All cells were maintained at 37°C in a humidified incubator with 5% CO_2_. Cells were tested for mycoplasma contamination by PCR using the Universal Mycoplasma Detection Kit (ATCC 30-1012K).

### Generation of PER2 knockout and heterozygous cell lines

PER2-edited lines were generated by CRISPR/Cas9-mediated editing with a single guide RNA. The *PER2*^−/−^ single knockout line (clone A-A2) was derived from WT cells, and the *TP53*^−/−^*/PER2*^−/−^ (clones A-E9, B-D8 and A-C7) and *TP53*^−/−^*/PER2*^+/−^ (clone sg2-1) lines from the *TP53*^−/−^ parental line. Clones A-A2, A-E9, and B-D8 were derived using sgRNA1, targeting *PER2* exon 6 (chr2:238,271,456–238,271,475, minus strand, GRCh38). Clones A-C7 and sg2-1 were derived using an independent guide, sgRNA2, targeting PER2 exon 5 (chr2:238,273,117–238,273,136, minus strand, GRCh38). Guide sequences are given in Table S2.

Guide oligonucleotides were cloned into pSpCas9(BB)-2A-Puro (PX459) v2.0. Plasmids were transfected with Lipofectamine LTX (Thermo Fisher Scientific), 1 µg plasmid DNA per 4 µL reagent, according to the manufacturer’s protocol. Transfected cells were selected with 5 µg/mL puromycin and single clones isolated by limiting dilution. Editing was confirmed by sequencing the target locus, which showed disruption of both *PER2* alleles in clones A-A2, A-E9, B-D8 and A-C7, and of a single allele in clone sg2-1. Absence or reduction of PER2 protein was confirmed by immunoblotting (Fig. S1A and S1C). Clone A-E9 was used for all experiments unless stated otherwise.

### Population doubling time

Cells (1×10^5^ per well) were seeded in 6-well plates and counted at regular intervals following an initial attachment period after seeding. The seeding count (t = 0) was excluded from the regression, as cells had not yet entered exponential growth. Cell counts were quantified using either an hemocytometer (four squares per sample) or a Countess automated cell counter (Countess 3, Invitrogen) (three counts per sample). Sampling intervals were approximately 18 h for WT, *TP53*^−/−^, and *PER2*^−/−^ lines, and approximately 23 h for the slower-growing *TP53*^−/−^/*PER2*^−/−^ line, to ensure that sampling remained within exponential phase for each line. Population doubling time was estimated for each replicate from the slope of a linear regression of log_2_-transformed cell counts against the observed collection times; only fits with R^2^ > 0.9 were retained. Doubling times reported in Fig. S1*C* were instead estimated from confluence by live-cell imaging, as described below.

### Doubling time by live-cell imaging

Cells were imaged hourly in an Incucyte S3C2 (Sartorius), acquiring nine fields per well with a 10× objective. Confluence was quantified from phase-contrast images using the Incucyte software. Doubling times were calculated from ln-transformed confluence in Python (v3.14.6) using SciPy (v1.18.0). For each well, the local growth rate was estimated as the slope of a 6-h sliding linear fit, and the exponential growth phase was defined as the longest period in which this rate remained at or above 80% of its maximum. The first hour after plate insertion was excluded. Doubling time was calculated as ln2/slope, with the slope obtained by linear regression of ln(confluence) on time within the exponential phase. Values are mean ± SD of three technical replicate wells from one experiment.

### Cell cycle and circadian synchronization

HCT116 cells (3×10^5^ per well) were seeded in 6-well plates and maintained in growth medium for 24 h. To synchronize the cell cycle in G1, growth medium was replaced for 24 h with starvation medium (McCoy’s 5A supplemented with penicillin/streptomycin). To synchronize the circadian clock, starvation medium was replaced for 1h with growth medium containing 200 nM dexamethasone (MP Biomedicals). Cells were then washed with PBS, returned to fresh growth medium, and maintained under these conditions until collection. Time is reported as hours post synchronization (HPS), defined as time elapsed from dexamethasone washout. Samples were collected every 3 h from 0 to 27 HPS, except for the MTT assay, which was sampled every 6 h from 0 to 30 HPS, and for the qPCR panel (Fig. 3*A* and *B*, and Fig. S4*C* and *D*) and metabolomics (Fig. 4, 5, and S5), which were collected at 4 and 16 HPS. For metabolomics, the seeding density was scaled to 100 mm dishes (see Metabolite extraction and mass spectrometry).

### Flow cytometry and cell cycle distribution

At designated time points, cells were collected, washed in cold PBS, fixed in cold 70% (v/v) ethanol, and stored at −20°C overnight. For DNA content analysis, cells were rehydrated in PBS, resuspended in hypotonic Krishan buffer (3.81 mM sodium citrate dihydrate, 69 µM propidium iodide, 0.005% (v/v) NP-40, 10 µg/ml RNase A) and incubated in the dark overnight at 4°C until acquisition. Samples were acquired on a BD FACSAria^™^ III Cell Sorter (Virginia Tech Flow Cytometry Facility). Voltages were set using unstained cells (10000 cells per sample). Analysis was performed in FlowJo v10. Cell cycle distributions were fitted using the Watson Pragmatic model with the G2 peak constrained (G2 = 2 x G1) and the G1 and G2 coefficients of variation adjusted to minimize the root-mean-square deviation (RMSD).

### MTT assay

Cells were synchronized as described above. At each timepoint, medium was replaced with 1 ml fresh growth medium, and 150 µL MTT reagent (MTT Cell Viability Assay Kit, KA1606, Abnova) was added per well. Plates were incubated for 4 h at 37°C. One milliliter of the solubilizer provided with the kit was then added per well and plates were incubated overnight at 37°C. Solubilized formazan was transferred to 1.5 ml tubes and stored in the dark at room temperature until all timepoints had been collected. Absorbance readings taken immediately after collection were compared with readings taken at the middle and at the end of the time course to confirm storage did not alter the measurement. Samples were transferred to 96-well plates, and absorbance was measured at 570 nm using a SpectraMax 190 plate reader (Molecular Devices). Values are reported as MTT reduction relative to WT at the same time point from three technical replicates.

### Protein extraction and immunoblotting

Cells were synchronized as described above. At the designated time points, cells were collected, flash frozen and stored at −80°C. Pellets were thawed on ice and lysed in lysis buffer (10 mM Tris-HCl pH 7.5, 137 mM NaCl, 1 mM EDTA, 10% (v/v) glycerol, 0.5% (v/v) NP-40, 80 mM β-glycerophosphate, 1 mM Na_3_VO_4_, 10 mM NaF) supplemented with protease inhibitors (1 µM pepstatin A, 50 µM leupeptin, 2 µg /ml aprotinin) for 30 min at 4°C on a rotator. Debris was pelleted at 14,000 × g for 15 min at 4°C and supernatant was collected. Protein concentration was determined with the Pierce BCA Protein Assay Kit (Thermo Fisher Scientific). Thirty micrograms of protein per lane were resolved by SDS-PAGE, except for H2AX and γH2AX for which 50 µg were loaded, and for knockout validation (Fig. S1*A*), for which 60 µg were loaded. Proteins were transferred onto PVDF membranes and blocked in 5% skim milk in 1x TBST for 1 h at room temperature. After blocking, membranes were washed in TBST and incubated with primary antibody overnight at 4°C (standard dilution 1:1000, Table S3). Membranes were washed in TBST, incubated with anti-mouse or anti-rabbit HRP-conjugated secondary antibody (1:5,000; Table S3) for 1 h at room temperature, washed, and developed with SuperSignal™ West Pico PLUS Chemiluminescent Substrate (Thermo Fisher Scientific). Images were acquired on a ChemiDoc Imaging System (Bio-Rad). For mild stripping, membranes were incubated three times for 10 min at room temperature in stripping buffer [1.5% (w/v) glycine, 0.1% (w/v) SDS, 1% (v/v) Tween-20, pH 2.2], washed with PBS and TBST, and blocked in 5% (w/v) skim milk in TBST. Membranes were incubated with the appropriate secondary antibody and imaged; absence of signal confirmed complete stripping before reprobing. Band intensities were quantified in ImageLab, v6.1 (Bio-Rad, v6.1) and normalized to the loading control detected on the same membrane. Phospho-CHK1(Ser345) was additionally normalized to total CHK1. Normalized values were then expressed relative to the 0 HPS value of each genotype (Fig. 2*C* and *E*, and Figs. S3*C* and S7*F*) or min-max scaled (Fig. 1*F*, S2*E* and the CHK1 panel of Fig. S3*C*) for display of temporal dynamics. Blots are representative of each experiment.

### EdU and BrdU double labeling and S-phase duration

Cells (1×10^6^ per dish) were seeded in 100 mm dishes and grown asynchronously in growth medium for 24h. Cells were pulse-labeled with 10 µM EdU (Invitrogen) for 30 min, washed twice with PBS, and incubated in growth medium containing 20 µM thymidine (Thermo Scientific) and 100 ng/ml nocodazole (thymidine chase medium). For BrdU labeling, chase medium was removed, cells were washed twice with PBS and incubated for 30 min in growth medium containing 10 µM BrdU (Thermo Scientific) and 100 ng/mL nocodazole. For the first timepoint (T0, 0.5 h) BrdU labeling followed the EdU pulse immediately. For subsequent time points, cells were held in chase medium for 1.5, 3.5, 5.5, 7.5, 9.5 or 11.5 h before BrdU labeling, giving nominal time points of 2, 4, 6, 8, 10, and 12h (T2-T12). Cells were washed once in PBS, trypsinized, pelleted, resuspended in 1 ml cold PBS, and fixed in cold 96% (v/v) ethanol. Additional samples collected at 0.5, 5.5, and 11.5 h were stained with DAPI to confirm nocodazole-induced G2/M arrest. Fixed cells were stored at 4°C before staining.

Fixed cells were rehydrated in PBS, denatured in 2N HCl containing 0.5% (v/v) Triton X-100 for 30 min at room temperature, washed in PBS and neutralized in 0.1 M borate buffer, pH 8.5. Cells were blocked for 5 min at room temperature in 1% (w/v) BSA, 0.5% (v/v) Tween-20 in PBS. EdU was detected by resuspension in click reaction buffer [8 mM CuSO_4_, 0.005 mM sulfo-Cy5 azide (Lumiprobe), 40 mM ascorbic acid in PBS] for 45 min at RT in the dark. Cells were returned to blocking buffer for 5 min, pelleted and washed in PBS. BrdU was detected with anti-BrdU antibody (clone MoBU-1, Invitrogen; 1:1,000, Table S3) in blocking buffer for 1 h at room temperature in the dark, followed by F(ab’)_2_ anti-mouse Alexa Fluor-488 (Invitrogen; 1:2,000) in blocking buffer for 1 h at room temperature in the dark. Cells were washed in PBS and held at 4°C until acquisition. For DAPI-only staining, Click-It and antibody incubations were omitted, and cells were resuspended after blocking in 200 µg /ml RNAse A and 1 µg /ml DAPI in PBS. This procedure follows Bialic et al. (33), with optimization of antibody concentrations.

Samples were acquired on a BD FACSAria III. Doublets were excluded, and cells were gated with the Spider Quad Gate tool in FlowJo v10 into double negative, EdU-positive (Cy5^+^/Alexa Fluor 488^-^), BrdU-positive (Cy5^-^/Alexa Fluor 488^+^), and double-positive (Cy5^+^/Alexa Fluor 488^+^) populations. The fraction of double-positive cells among all EdU-labeled cells, EdU^+^BrdU^+^/ (EdU^+^ + EdU^+^BrdU^+^) was plotted against chase time. S-phase duration (Ts) was defined as the x-intercept of the linear regression for each replicate. Trailing points where the double-positive fraction stopped monotonically declining (indicating the signal had reached the assay’s floor) were excluded. Replicates were WT and *TP53*^−/−^*/PER2*^−/−^, n=3; *TP53*^−/−^ and *PER2*^−/−^, n=4. Genotypes were compared with WT using the Kruskal-Wallis test with Dunn’s post hoc test (Fig. 2*A*).

### Reverse transcription quantitative PCR

Cells were synchronized as described above. At designated time points, cells were washed in cold PBS, collected in TRIzol™ reagent (Invitrogen), and stored at −80°C. Total RNA was extracted using the Direct-zol™ RNA Miniprep Kit (Zymo Research) according to manufacturer’s instructions. RNA concentration and purity were assessed with a NanoDrop 2000 spectrophotometer (Thermo Scientific). One microgram of RNA was reverse transcribed with the LunaScript® RT SuperMix Kit (New England Biolabs) and cDNA was diluted 1:10 before analysis. qPCR was performed on a CFX96 Real-Time PCR Detection System (Bio-Rad) with the following program, 50°C for 2 min, 95 °C for 10 min, followed by 44 cycles of 95°C for 15 sec and 60°C for 1 min, with fluorescence acquisition during the combined annealing and extension step. Melt curve analysis was performed from 65°C to 95°C in 0.5°C increments with a 15 sec hold per step. A ramp rate of 1.6 °C/s was applied throughout. Expression was normalized to *TBP* and relative expression was calculated as 2^−ΔCt^, where ΔCt = Ct(target) − Ct(*TBP*). Three technical replicates were averaged per sample, and data are reported as mean ± SD of three biological replicates. Primer sequences are listed in Table S4.

### Metabolite extraction and mass spectrometry

HCT116 cells (2.7×10^6^) were seeded in 100 mm dishes, maintained in growth medium for 24 h, synchronized as described above and collected at 4 and 16 HPS. Nine biological replicates (dishes) were collected per condition; four for LC-MS, four for GC-MS and one for cell count and protein extraction (used for normalization). Metabolites were analyzed using two platforms, a Shimadzu GCMS-TQ8050 NX EI/CI/NCI system and an Agilent 6545 Q-TOF coupled to UHPLC.

For GC-MS-based analysis of nucleotides, cells were harvested in 80% (v/v) methanol in water containing d_4_-succinate (3.0 µg/sample) and d_27_-myristic acid (2.25 µg/sample) as internal standards. Following centrifugation (13,000 × g, 4°C, 10 min), the supernatant was dried under vacuum (Savant SpeedVac, Thermo Fisher Scientific) overnight. Dried extracts were resuspended in 40 µL of 40 mg/mL O-methoxylamine hydrochloride in pyridine and incubated with shaking for 90 minutes at 30°C. Following this treatment, 96 μL of MSTFA (Agilent Technologies) was added to each sample suspension, and the samples were incubated at 37°C for a further 2 h with shaking. GCMS analyses were performed by splitless injection of 1 μL of derivatized sample extract into the GC inlet, operated at 250°C. Gas chromatography was performed on a 30 m Agilent/J&W DB-5 column (0.25 mm internal diameter, 1 μm film thickness). The GC oven initial temperature of 100°C was held for 4 min, followed by a 10°C/min ramp to 320°C, with a final hold time of 29 min. The GC inlet carrier gas flow was also operated in programmed mode, concurrent with the oven temperature program. The initial helium carrier flow setting of 39 cm/s linear velocity was held constant for 33.5 minutes, followed by a 7 cm/s/min ramp to 100 cm/s. This final linear velocity was then held constant for 12.8 minutes. A set of n-alkane standards (C10 - C40) was run on each day of analysis for subsequent calculation of retention indices for detected compounds.

GCMS instrument operation and data acquisition were performed in Shimadzu LabSolutions software. Metabolites were detected using custom software drew on three sources of information, the Wiley Registry/NIST 2020 Mass Spectral Library (~3 million entries), the Shimadzu Smart Metabolites Database (~500 entries) and an in-house library generated from standards run on the same system (~80 entries). The Shimadzu LabSolutions similarity search function was first used to match spectra to entries in the Wiley Registry/NIST 2020 Mass Spectral Library. Custom algorithms were then used to match detected mass fragments (ions) to the entries in the Shimadzu Smart Metabolites Database and the in-house library. In the last two searches, detection was based on the presence of either a relatively unique mass fragment or an alignment of 2-4 characteristic fragments at the expected retention index. The abundance of detected metabolites was assessed as the area under the respective peak of the total Ion Chromatogram (TIC) in Shimadzu LabSolutions similarity search, or as the sum of the amplitudes of the respective peaks in the extracted ion chromatogram (EIC) corresponding to 1-4 characteristic mass fragments. The data from the three searches were merged. If a metabolite was detected by more than one search, preference was given in the order in-house library, then Shimadzu Smart Metabolites Database, then Wiley Registry/NIST library. The abundances were normalized to d_4_-succinate and to the total protein.

For LC-MS-based measurements of deoxyribonucleoside triphosphates (dNTPs), cells were extracted in acetonitrile:methanol:water (40:20:20, v/v/v) containing 1.5 µM thymine-d4 as internal standard. Chromatographic separation was performed on an Agilent InfinityLab Poroshell 120 HILIC-Z column (2.1 x 100 mm, 1.9 μm). An inline Agilent 0.3 μm steel frit filter was used upstream of the column in lieu of a protective guard column. Analyses were conducted at 15°C with a 2 μL injection. The mobile phase consisted of three components. Mobile phase A was an aqueous 0.01 M ammonium acetate solution, pH adjusted to 9.5 with ammonium hydroxide. Mobile phase B was a 90:10 (v/v) acetonitrile/water solution, also containing 0.01 M ammonium acetate and pH adjusted to 9.5 with ammonium hydroxide. Mobile phase C was an aqueous 0.01 M ammonium phosphate solution. All mobile phases (A, B, and C) also contained Agilent InfinityLab deactivator additive (medronic acid) at 5 μM to suppress interactions of phosphorylated analytes with iron in the HPLC steel flow path. Throughout the gradient, mobile phase C was delivered at a constant 1%. The gradient began with solvent A at 9% for 1 min. Solvent A was then increased from 9% to 21% over 7 min, from 21% to 39% over the next 4 min, from 39% to 89% over 3 min, and held at 89% for 3 min. Solvent A was then decreased to its initial 9% over 1 min, and the system was held at 9% A for 6 min to re-equilibrate. The total run time was 25 min. Under these conditions, the retention times for dTTP, dATP, dCTP, and dGTP were 8.76, 9.33, 9.97, and 9.98 min, respectively. Mass spectrometric detection was performed using the Agilent Dual AJS electrospray ionization (ESI) ion source, operating in negative ion mode. Nozzle voltage was set to 1 kV, and the ion transfer capillary voltage was 3.5 kV. The drying gas temperature was 320°C at 3.0 L/min. The sheath gas temperature was 350°C at 11 L/min. Analyte identification was based on exact monoisotopic molecular weight and retention time; therefore, no analyte fragmentation was employed. The abundance of metabolites was assessed as the area under the peak detected under constraints of matching exact mass and expected retention time. The abundances were normalized to thymine-d_4_ and to the total protein assessed in respective samples.

Genotypes were compared using a two-way mixed-model with Dunnett’s multiple comparisons test. WT was the reference group for all comparisons at the respective time points, and p < 0.05 was considered significant. Data are presented as box-and-whisker plots (median and 25th–75th percentiles; whiskers, minimum–maximum values) with individual data points shown.

### Lentiviral production, transduction, and reporter cell lines

pLenti-PGK-Hygro-PIP-FUCCI and pLenti-CMV-Blast-PIP-FUCCI were obtained from Addgene (plasmids #138714 and #138715, respectively). Lentiviral particles were produced by transfecting HEK293T cells with a second-generation packaging system, using 750 ng psPAX2, 250 ng pMD2.G, and 1,000 ng transfer plasmid, complexed with Lipofectamine LTX (Thermo Fisher Scientific) according to the manufacturer’s instructions. Medium was replaced 18 h after transfection, and viral supernatant was collected 48 h later, centrifuged (400 g, 4 min, room temperature), and filtered before transduction of HCT116 cells. For direct transfection, HCT116 cells were transfected with pLenti-PGK-Hygro-PIP-FUCCI or pLenti-CMV-Blast-PIP-FUCCI using the same protocol. Stable integrants were selected with blasticidin S (5 μg/ml pLenti-CMV-Blast-PIP-FUCCI) or hygromycin B (400 μg/ml pLenti-PGK-Hygro-PIP-FUCCI). PIP-FUCCI reporter cells were used as polyclonal populations.

### Live imaging and single-cell cell cycle analysis

PIP-FUCCI–expressing cells (8 × 10^4^) were seeded in 12-well plates and imaged every 15 min on an Incucyte (Sartorius, S3C2), acquiring 9 fields per well in brightfield, green (300 ms) and red (400 ms) channels. Images were scaled and overlaid with brightfield for visualization. Single cells were tracked manually from birth to division on these overlays, and the resulting coordinates were applied to the unscaled images to extract CDT1 (green) and Geminin (red) intensities. Each signal was normalized to the interval [0, 1].

For cell cycle analysis, cells were filtered through a two-stage quality control pipeline. Raw signal quality required the maximum fluorescence of each cell in both channels to exceed the dataset-wide 10th percentile; cells below this threshold were excluded as out-of-focus or mis-segmented. Normalized signal required a dynamic range of at least 0.15 in both channels, a CDT1:Geminin ratio > 2.0 during the first 1.5 h of tracking, no tracking gap exceeding twice the median acquisition interval, a track duration of at least 8 h comprising ≥ 10 frames, and signal saturation in fewer than 10% of frames. Cells failing any criterion were excluded.

Signals were smoothed with a Gaussian filter (σ = 1 frame) before transition detection in Fiji (ImageJ 1.54p). The G1/S transition was assigned to the first time point at which CDT1 fell and remained below 50% of its early-G1 maximum for at least 0.5 h; cells with a G1 duration below 1 h were excluded as artifactual. The S/G2 transition was assigned to the first sustained CDT1 rise exceeding 0.07 normalized units above the CDT1 minimum and sustained for at least 0.5 h, with the search window beginning at least 3 h after the G1/S transition. Cells without a detectable CDT1 rise in G2 could not be assigned an S/G2 transition and were excluded from the phase duration analysis. These cells were analyzed separately as described below (Fig. S6). G1 duration was measured from track onset to G1/S, S-phase duration from G1/S to S/G2, and G2/M duration from S/G2 to the last tracked frame; the G2/M interval therefore includes mitosis and is reported as G2/M throughout. Outliers in S and G2/M duration were identified by the interquartile range method (multiplier 1.5) within each genotype and excluded after manual inspection of individual traces. Phase durations were compared with WT using Kruskal-Wallis test with Dunn’s post hoc test (Fig. 6*B*).

Cells that passed quality control and showed a CDT1^1−17^ rise in G2 meeting the criterion above were labeled as “G2 CDT1 detected”. Cells that divided but showed no detectable re-accumulation of CDT1^1−17^ were labeled as “G2 CDT1 undetected”. The fraction of “G2 CDT1 undetected” cells was calculated relative to all QC-passing cells of each genotype. Total cell cycle duration was defined as the interval from cell birth to division. The S/G2 boundary cannot be assigned in “G2 CDT1 undetected” cells, and the outlier exclusion applied to phase durations in Fig. 6B was therefore not applied to this analysis. All QC-passing cells were included. Total cell cycle durations in “G2 CDT1 detected” and “G2 CDT1 undetected” cells were compared by two-tailed Mann-Whitney U test, with each genotype tested separately, and p values were corrected for the four genotype comparisons by Bonferroni correction. Medians and interquartile ranges are reported. Analysis was performed in Python (v3.14.6) using SciPy (v1.18.0) and the scikit-posthocs package (v0.18.0).

### Immunofluorescence microscopy

Cells were seeded at same density on acid-treated glass coverslips and grown asynchronously. Where indicated, cells were pulse-labeled with 10 µM EdU for 30 min before fixation in 3.7% (v/v) formaldehyde for 10 min at room temperature. Cells were permeabilized in 0.5% (v/v) Triton X-100 in PBS for 20 min and blocked in 3% (w/v) BSA in PBS for 1 h at room temperature. EdU was detected with the click reaction buffer described above. Cells were incubated with primary antibodies for 2 h at room temperature and with secondary antibodies for 1 h at room temperature (Table S3). DNA was counterstained with 500 ng/mL DAPI for 10 sec, and coverslips were mounted in ProLong Gold Antifade Mountant (Thermo Fisher Scientific). Images were acquired on a Leica Stellaris 8 confocal microscope using a 40x or 63x objective.

### Quantification of multinucleation

Cells were co-stained for DNA (DAPI), F-actin (phalloidin), and phospho-histone H3 (Ser10; H3 S10) to mark mitotic cells. Nuclei were segmented automatically from the DAPI channel in Fiji (ImageJ 1.54p) (Li auto-thresholding, watershed separation of touching nuclei, particle size ≥700 px^2^ at 40× and ≥800 px^2^ at 63×, edge-touching objects excluded). Multinucleated cells were then identified by manual review of merged DAPI/F-actin/H3 S10 composite images. Cells containing more than one DAPI-positive nucleus within a single F-actin-defined cell boundary were scored as multinucleated (MN). H3 S10-positive mitotic cells were excluded from scoring to avoid conflating mitotic chromatin morphology with multinucleation. Classification was performed manually by a reviewer who was not blinded to genotype; image review order was randomized within each genotype and interleaved among genotypes to reduce sequential scoring bias. The percentage of multinucleated cells was calculated per image as MN / total nuclei × 100 and averaged over images within each biological replicate (independent imaging session/date) to give one value per replicate. Genotype means were calculated from n = 3 (WT), 3 (*PER2*^−/−^), 4 (*TP53*^−/−^), and 4 (*TP53*^−/−^/*PER2*^−/−^) independent biological replicates. Genotypes were compared using one-way ANOVA with Dunnett’s post hoc test against WT (Fig. 6*D*).

### 53BP1 foci image analysis

Nuclear segmentation was performed on the DAPI channel using a Gaussian blur (σ = 2) followed by Otsu automatic thresholding, hole-filling and watershed separation of touching nuclei. Segmented objects were filtered by area (60–2,000 px^2^) and circularity (0.6–1.0), and objects touching the image edges were excluded. EdU status was scored per nucleus using a fixed intensity threshold. The threshold was derived by Otsu automatic thresholding of a validation set of images adjusted downward following visual inspection to accommodate dimmer images and applied uniformly to all genotypes. 53BP1 foci were detected within each nucleus after rolling-ball background subtraction (radius 5 pixels), Gaussian blur (σ = 1) and Yen automatic thresholding, and were counted per nucleus. Image analysis was performed in Fiji (ImageJ 1.54p). 53BP1 foci counts per nucleus were compared among genotypes separately within the EdU-negative and EdU-positive subpopulations. As foci counts were non-normally distributed (right-skewed and bounded at zero), the Kruskal-Wallis test was used to test for an overall difference among the four genotypes within each subpopulation. Where the Kruskal-Wallis test was significant (α = 0.05), all pairwise comparisons were performed using Dunn’s post-hoc test with Bonferroni correction. Statistical analysis was performed in Python (v3.12.3) using SciPy (v 1.13.1) and scikit-posthocs (v 0.16.0) packages.

### Quantification and statistical analysis

Statistical tests are stated for each experiment above and in the corresponding figure legends. Unless specified otherwise, analyses were performed in GraphPad Prism (v8.01 and v10.4.1). Effect sizes were calculated as Hedges’ g for independent-group comparisons, using pooled standard deviations and small-sample bias correction in Python (v3.12.3) using SciPy package. Two-sided 95% confidence intervals were calculated for each estimate. Positive g values denote higher values relative to WT. Significance was set at p < 0.05 throughout. The unit of analysis differs between experiments and is reported as independent experiments (Fig. 1*A*), biological replicates (Fig. 2*A*, 3*A*-*F*, 4, 5, and 6*D*, and Figs. S4*C* and *D* and S5), technical replicates (Fig. 1*D* and S1*C*), repeated densitometric measurements (Fig. 1*F*, 2*C* and *E*, Figs. S2*E* and *G*, S3*C*, and S7*E* and *F*) and individual cells or nuclei (Fig. 6*B* and *F*, and Fig. S6*B*).

## Data, Materials, and Software Availability

The original metabolomics data files are publicly available in the Harvard Dataverse repository (https://doi.org/10.7910/DVN/QQAW4M). Time-lapse imaging datasets have been deposited in the BioImage Archive [accession number is pending]. Custom code for a single-cell cell cycle analysis, 53BP1 focus quantification and nuclear segmentation is available at https://doi.org/10.5281/zenodo.24325748. HCT116 *PER2*^−/−^ and *TP53*^−/−^/*PER2*^−/−^ clones and PIP-FUCCI reporter lines are available from the corresponding author under a material transfer agreement with Virginia Tech.

## ACKNOWLEDGEMENTS

We thank Dr. J. Webster for comments and proofreading of the manuscript, all members from the Integrated Cellular Responses Laboratory for feedback on the manuscript. We thank Dr. James W. Smyth (Center for Vascular and Heart Research at Fralin Biomedical Research Institute at Virginia Tech Carilion) for access to the Incucyte (Sartorius, S3C2) live-cell imaging system. This study was funded by the Fralin Biomedical Research Institute to C.V.F. and NIHR01HL184522 to J.S.W. Generative AI (Anthropic Claude, Opus 5.5 and Opus 5) was used for language editing, consistency checking of figure and table cross-references, and literature searching during manuscript preparation. No AI tool was used in experimental design, data generation, analysis or interpretation, or in the preparation of figures. The authors reviewed and verified all AI-assisted content and take full responsibility for it.

## AUTHOR CONTRIBUTIONS

E.K., A.Z., J.S.W., and C.V.F. designed research; E.K., T.B., and A.Z. performed research; T.B. contributed new reagents/analytical tools; E.K., A.Z. analyzed data; and E.K. and C.V.F. wrote the paper.

## SUPPLEMENTAL TABLES

**Table S1. Pairwise comparisons of 53BP1 foci per nucleus**. All pairwise comparisons among the four genotypes for the data shown in Fig. 6*F*, reported separately for the EdU-negative and EdU-positive subpopulations. Foci counts were compared by Kruskal-Wallis test among all four genotypes, followed by Dunn’s post-hoc test with Bonferroni correction for multiple comparisons. Corrected p values are given together with the corresponding significance symbol and are capped at 1. ns, not significant; *** p < 0.001; **** p < 0.0001. The number of nuclei analyzed per genotype and subpopulation is given in the legend to Fig. 6F.

**Table S2. Guide sequences used to generate PER2 knockout cell lines**. Two single guide RNAs (sgRNAs) targeting human PER2 were used to generate the *PER2*^−/−^ and *TP53*^−/−^*/PER2*^−/−^ HCT116 lines. Forward and reverse oligonucleotides are given 51→31 and include the 51 adapter sequences required for cloning into the sgRNA expression vector (see Methods). Target sites are given as GRCh38 coordinates, with the targeted strand indicated.

**Table S3. Antibodies used in this study**. Antibodies are grouped by application, immunoblotting, flow cytometry, and immunofluorescence. For each reagent the supplier catalog number, Research Resource Identifier (RRID), and working dilution are given. Dilutions apply to all experiments unless stated otherwise in the Methods. Secondary antibodies are listed within the application in which they were used; the same F(ab’)_2_ anti-mouse Alexa Fluor 488 conjugate was used for flow cytometry and for immunofluorescence at different dilutions. XFD488 phalloidin is a fluorescent F-actin probe rather than an antibody and is listed here for completeness, and no RRID is available for it.

**Table S4. Primer sequences used for reverse transcription quantitative PCR**. Forward and reverse primer sequences (51 to 31) and expected amplicon size are given for each transcript analyzed in Figs. 3 and S4. The panel comprises 24 nucleotide metabolism enzymes and 9 circadian clock genes, together with *TBP*, which served as the reference transcript. Relative expression was calculated as 2^−ΔCt^ normalized to *TBP*. Product specificity was assessed by melt curve analysis as described in *Materials and Methods*.

## SUPPLEMENTAL FIGURES

**Fig. S1. Validation of the cell lines and effect of PER2 gene dosage on doubling time in HCT116 and NIH3T3 cells**. (*A*) Whole cell lysates (60 μg) from WT, *TP53*^−/−^, *PER2*^−/−^, and *TP53*^−/−^*/PER2*^−/−^ HCT116 cells were resolved by SDS-PAGE and probed for PER2 and p53 to verify the knockout lines, with α-TUBULIN and VINCULIN as loading controls (*left panel*). PER2 is absent in *PER2*^−/−^ and *TP53*^−/−^*/PER2*^−/−^ cells, and p53 is absent in *TP53*^−/−^ and *TP53*^−/−^*/PER2*^−/−^ cells. Molecular weights are given in kDa. *Right panel*, HCT116 cells were seeded at identical density and collected at regular intervals, with collection windows adjusted per line to ensure sampling within exponential phase. Population doubling time was estimated from the slope of log_2_-transformed cell counts versus time for each replicate using linear regression (R^2^ > 0.9 for all fits). Three independently derived double knockout clones are shown. Clones A-E9 and B-D8 were generated with sgRNA1, targeting PER2 exon 6, and clone A-C7 with an independent guide, sgRNA2, targeting exon 5. In all three clones, disruption of both PER2 alleles was confirmed by sequencing of the targeted locus. A-E9 is the clone used throughout this study. Data are mean ± SD with individual replicates shown (WT and *TP53*^−/−^*/PER2*^−/−^ A-E9, n = 14, reproduced from Fig. 1A; *TP53*^−/−^*/PER2*^−/−^ A-C7 and B-D8, n = 3). All three clones have longer doubling times than WT. A-C7 and B-D8 are indistinguishable from each other and both differ from A-E9. These data are consistent with PER2 loss on a p53-null background lengthening doubling time irrespective of guide or clone, without establishing quantitative equivalence between independently derived clones. (*B*) Doubling time was measured as in (*A*) for NIH3T3 mouse fibroblasts. *Trp53*^−/−^ and *Per2*^−/−^ lines were generated by CRISPR. The double-deficient condition was obtained by transfecting *Trp53*^−/−^ cells with siRNA targeting *Per2* (*Trp53*^−/−^*/siPer2*). Whole cell lysates (30 μg) were analyzed by immunoblotting (*top left panel*) and Per2 levels quantified and normalized to Gapdh (bottom left panel, n = 3). *Right panel*, WT (n = 6), *Trp53*^−/−^ (n = 3), *Per2*^−/−^ (n = 3), *Trp53*^−/−^*/siPer2* (n = 3), mean ± SD. *Trp53*^−/−^/*siPer2* cells have longer doubling times than WT, *Trp53*^−/−^, and *Per2*^−/−^ cells. Neither *Trp53*^−/−^ nor *Per2*^−/−^ differs from WT. (*C*) Whole cell lysates (60 μg) from WT, *TP53*^−/−^*/PER2*^−/−^ (clone B-D8) and *TP53*^−/−^*/PER2*^+/−^ (clone sg2-1, derived from *TP53*^−/−^ HCT116 cells transduced with sgRNA2) were analyzed by immunoblotting for PER2 and p53 (*left panel*, one representative well of three shown). A non-specific band of approximately 37 kDa (n.s.) that is constant in all lanes is shown as loading control. Lanes marked X contain samples not relevant to this experiment and are excluded from interpretation. PER2 is undetectable in B-D8 and reduced relative to WT in clone sg2-1. Sequencing of the targeted locus confirmed disruption of a single PER2 allele in that clone. PER2 levels were quantified and normalized to the non-specific band (*t-test*, n = 3 technical replicate wells from the same experiment). *Middle panel*, growth curves of the three lines plotted as confluence on a logarithmic scale. Data are mean ± SD of three technical replicate wells from one experiment, and error bars smaller than the data points are not visible. Colored points mark the exponential phase used to estimate doubling time; grey points were not included in the fit. *Right panel*, doubling times estimated from the exponential phase of the curves in the middle panel, mean ± SD of three technical replicate wells from one experiment. Doubling time in clone sg2-1 is intermediate, longer than in WT and shorter than in B-D8, consistent with a gene-dosage effect of PER2 on a p53-null background. Statistical analysis for (*A*), Brown-Forsythe ANOVA with Games-Howell post-hoc test applied to all pairwise comparisons. Doubling times in (*B*) were analyzed on the growth rate scale (μ = ln2/doubling time) in a many-to-one design, comparing each group with *Trp53*^−/−^*/siPer2* by Welch’s t-test with Holm-Šídák correction for multiple comparisons. Per2 quantification in (*B*) and doubling time comparisons in (*C*), one-way ANOVA with Tukey’s multiple comparisons test. Comparisons in (*C*) are among technical replicate wells of a single experiment and describe within-experiment variation. ns, not significant; * p < 0.05; ** p < 0.01; *** p < 0.001; **** p < 0.0001.

**Fig. S2. Cell cycle marker and circadian clock protein expression in synchronized HCT116 cells**. (*A*–*D*) Western blot analysis of PER2, BMAL1, p53, p21, and CYCLIN E1 in synchronized (*A*) WT, (*B*) *TP53*^−/−^, (*C*) *PER2*^−/−^, and (*D*) *TP53*^−/−^*/PER2*^−/−^ cells, following the protocol in Fig. 1*B*. Equal amounts of protein (30 μg) were resolved by SDS-PAGE and probed with the indicated antibodies. Colored dots at the right of each blot identify the membrane on which that signal was obtained. Blots marked with the same color were developed from the same membrane, including blots shown in the corresponding genotype panel of Fig. 1*E* (WT, panel *A*; *TP53*^−/−^, panel *B*; *PER2*^−/−^, panel *C*; *TP53*^−/−^*/PER2*^−/−^, panel *D*). Colors are assigned independently within each genotype panel and do not correspond between genotypes. Loading controls are shown for each membrane, GAPDH in all four panels, with β-ACTIN in (*A*) and (*C*), α-TUBULIN in (*B*), and VINCULIN in (*D*). Molecular weights are given in kDa. The PER2 blots in (*C*) and (*D*) and the p53 blots in (*B*) and (*D*) show the expected absence of signal in the corresponding knockout lines. (*E*) Quantification of blots shown in (*A*–*D*) for p53 (WT and *PER2*^−/−^ only, the remaining lines being p53 null), p21 and CYCLIN E1. Band intensities were normalized to loading control and plotted as min-max scaled values. As each series is scaled independently, amplitudes are not comparable between genotypes or proteins. Data are the mean of three repeated densitometric measurements per time point. No statistical comparison was performed. Arrows mark 9 HPS, at which p21 and CYCLIN E1 levels decline in all four genotypes, consistent with a comparable timing of the G1/S transition. (*F*) Western blot analysis of WEE1 in synchronized WT, *TP53*^−/−^, *PER2*^−/−^, and *TP53*^−/−^*/PER2*^−/−^ cells, following the protocol in Fig. 1B, with GAPDH as loading control. Equal amounts of protein (30 μg) were resolved by SDS-PAGE. Molecular weights are given in kDa. In all four genotypes WEE1 signal is higher between 3 and 12 HPS and lower thereafter. (*G*) Quantification of WEE1 from (*F*), normalized to GAPDH. Each subplot shows WT versus one knockout line, and the WT data are the same in the three subplots. Data are the mean ± SD of three repeated densitometric measurements of a single membrane, with error bars shown only where they exceed the marker size. No statistical comparison was performed. WEE1 values are comparable between genotypes through 21 HPS. At 24 and 27 HPS, values in *TP53*^−/−^*/PER2*^−/−^ cells are lower than in WT. Abbreviations: HPS, hours post synchronization.

**Fig. S3. S-phase labeling protocol, loading controls, and quantification of replication stress and DNA damage markers**. (*A*) Schematic of the EdU/BrdU pulse-labeling protocol used to measure S-phase duration in Fig. 2*A*. Asynchronously growing cells were pulse labeled with 10 μM EdU (30 min), then incubated in medium containing 20 µM thymidine (dT) and 100 ng/ml nocodazole (noco) for increasing time durations, followed by a 30 min 10 μM BrdU pulse in the presence of nocodazole. Four representative timepoints of the seven collected are shown (T0, 0.5 h; T2, 2 h; T4, 4 h; TS, S-phase duration). EdU is shown in pink, BrdU in green and the thymidine and nocodazole chase in yellow. The red cross indicates nocodazole-imposed mitotic arrest. At TS, the last EdU-labeled cells have completed replication and no longer incorporate supplied BrdU (grey box). (*B*) Loading controls for the immunoblots shown in Fig. 2B, for synchronized WT, *TP53*^−/−^, *PER2*^−/−^ and *TP53*^−/−^*/PER2*^−/−^ cells, following the protocol in Fig. 1*B*. Equal amounts of protein (30 μg) were resolved by SDS-PAGE, and GAPDH or α-TUBULIN was detected on each membrane as indicated. Colored dots at the right of each blot identify the membrane and correspond to the dots beside the proteins detected on that same membrane in the matching genotype panel of Fig. 2*B*. Colors are assigned independently within each genotype panel and do not correspond between genotypes. Molecular weights are given in kDa. (*C*) Quantification of CHK1 (WT and *PER2*^−/−^ cells), phospho-CHK1(Ser345), CHK2, and γH2AX (all four genotypes for the last three) following the protocol in Fig. 1*B*. CHK1, phospho-CHK1(Ser345) and CHK2 were quantified from the blots in Fig. 2B, and γH2AX from the blots in Fig. 2D. Phospho-CHK1(Ser345), CHK2 and γH2AX were normalized to the respective loading control and to the 0 HPS value of each genotype; WT is plotted on the right y-axis for phospho-CHK1(Ser345) to accommodate differences in signal magnitude. CHK1 values were additionally min-max scaled. Data are the mean of three repeated densitometric measurements per time point, and error bars, where visible, indicate the SD of these repeated measurements. No statistical comparison was performed. Grey shading marks the WT series in the phospho-CHK1(Ser345) and γH2AX plots. The red arrow marks 9 HPS, at which total CHK1 is higher in *PER2*^−/−^ than in WT cells. This accounts for the absence of a replication-associated increase in phospho-CHK1(Ser345) when the signal is normalized to total CHK1 (Fig. 2*C*). Total CHK2 is higher in WT than in the three knockout lines from 6 HPS onward. γH2AX signal is higher in *TP53*^−/−^ and *TP53*^−/−^*/PER2*^−/−^ cells than in WT and *PER2*^−/−^ cells throughout the time course. Unlike Fig. 2E, where γH2AX was normalized to both H2AX and loading control, γH2AX here is normalized to loading control alone, provided for comparison. Abbreviations: dT, thymidine; HPS, hours post synchronization; noco, nocodazole.

**Fig. S4. Loss of p53, PER2, or both is associated with altered expression of nucleotide metabolism enzymes and core circadian clock genes**. (*A*) Schematic of pyrimidine biosynthesis, salvage and catabolism, with *de novo* (pink), salvage or catabolic (blue), and interconversion (cream) enzymes indicated, as in Fig. 4. (*B*) Schematic of purine biosynthesis, salvage and catabolism, colored as in (*A*) and as in Fig. 5. The boxed inset shows two general reactions, phosphorylation of a nucleoside diphosphate by NME1 and dephosphorylation of a nucleoside monophosphate by NT5E, which act on multiple nucleotides rather than at a single position in the pathway. (*C*) Relative expression of the indicated nucleotide metabolism enzymes in synchronized WT, *TP53*^−/−^, *PER2*^−/−^ and *TP53*^−/−^*/PER2*^−/−^ cells, collected at 4 and 16 HPS. Relative expression is 2^−ΔCt^ normalized to *TBP*. Together with the six genes shown in Fig. 3*B*, this gene set underlies the heatmap in Fig. 3*A*. Data are shown as individual replicates with mean ± SD (n = 3 biological replicates). Statistical analysis, two-way ANOVA (factors, cell line and time after synchronization) with Šídák correction for post-hoc comparisons against WT within each time point. ns, not significant; * p < 0.05; ** p < 0.01; *** p < 0.001; **** p < 0.0001. (*D*) Relative expression of core circadian clock genes in the same samples, analyzed and presented as in (*C*). The BMAL1 time course over the full synchronization protocol is shown in Fig. 3F. Abbreviations: HPS, hours post synchronization; N, nucleoside; NDP, nucleoside diphosphate; NMP, nucleoside monophosphate; NTP, nucleoside triphosphate; Pi, inorganic phosphate; PRA, 5-phosphoribosylamine; PRPP, phosphoribosyl pyrophosphate.

**Fig. S5. Targeted metabolomics of purine and pyrimidine pathway intermediates in all four genotypes**. (*A*) Purine pathway intermediates (inosine, adenosine, AMP, glutamine, IMP, XMP, dATP, guanosine, GMP, GDP, and dGTP) for WT, *TP53*^−/−^, *PER2*^−/−^, and *TP53*^−/−^*/PER2*^−/−^ cells at 4 HPS (G1-enriched population, PER2 protein peak) and 16 HPS (mid/late S phase, PER2 protein trough; Fig. S2*A*), corresponding to the pathway positions shown in Fig. 5. The corresponding main figure shows only the WT and double knockout comparison. Metabolite abundance is given in arbitrary units (a.u.). Pale yellow shading marks the deoxyribonucleoside triphosphate end products of the pathway, dATP and dGTP. Boxes show the median and 25^th^–75^th^ percentiles, whiskers show minimum and maximum, and individual points are shown. Arrows indicate pathway direction. (*B*) Pyrimidine pathway intermediates (uracil, uridine, dCTP, glutamine, orotic acid, UMP, CTP, CMP, thymine, thymidine, TMP, dTTP) for the same four genotypes and time points, corresponding to the pathway positions shown in Fig. 4. Pale yellow shading marks dCTP and dTTP. Plotting conventions are as described in (*A*). Arrows indicate pathway direction. Glutamine is plotted in both panels from the same measurements. For both panels, n = 4 biological replicates, except for inosine, adenosine, AMP, glutamine, XMP, guanosine, uracil, uridine, UMP, TMP and thymine at 4 HPS in *PER2*^−/−^ cells, where one replicate was below detection. Statistical analysis was performed on all four genotypes, two-way mixed-effects model with genotype and time as factors and WT as the reference group at each time point, followed by Dunnett’s multiple comparisons test. Samples are independent and not matched; therefore no sphericity correction applies. ns, not significant; * p < 0.05; ** p < 0.01; *** p < 0.001; **** p < 0.0001. Abbreviations: a.u., arbitrary units; HPS, hours post synchronization; TMP, thymidine monophosphate.

**Fig. S6. Total cell cycle duration in cells with and without detectable CDT1**^**1−17**^ **re-accumulation in G2 phase**. (*A*) Percentage of tracked cells in which CDT1^1−17^ signal did not re-accumulate above the detection threshold during G2 phase, shown for each genotype and colored by genotype. Values are WT, 40%; *TP53*^−/−^, 14%; *PER2*^−/−^, 53%; and *TP53*^−/−^*/PER2*^−/−^, 13%, calculated from the cell numbers given in (*B*). No statistical comparison was performed. (*B*) Total cell cycle duration, measured from cell birth to division, of cells with (colored) and without (grey) detectable CDT1^1−17^ re-accumulation in G2 phase. Dots represent individual cells. Bars show the median and interquartile range. n (detected/undetected), WT 78/53; *TP53*^−/−^ 120/19; *PER2*^−/−^ 82/91; *TP53*^−/−^*/PER2*^−/−^ 130/19. All QC-passing cells are shown, and the phase-duration outlier exclusion used in Fig. 6*B* was not applied (see Methods). Statistical analysis, two-tailed Mann-Whitney U test with Bonferroni correction within each genotype. ns, not significant; WT p = 0.002 (**); *TP53*^−/−^ p = 0.0643 (ns); *PER2*^−/−^ p < 0.0001 (****); *TP53*^−/−^*/PER2*^−/−^ p = 1.000 (ns). Cells with shorter cycles spend less time in G2, and these data therefore do not distinguish an association between absent CDT1^1−17^ re-accumulation and faster cycling from reduced detectability of re-accumulation over a shorter G2. Abbreviations: QC, quality control.

**Fig. S7. p42/p44 (ERK2/ERK1) phosphorylation dynamics in the four genotypes**. (*A*-*D*) Western blot analysis of phospho-p42/p44 (Thr202/Tyr204) and p42/p44 in synchronized (*A*) WT, (*B*) *TP53*^−/−^, (*C*) *PER2*^−/−^ and (*D*) *TP53*^−/−^/ *PER2*^−/−^ cells, following the protocol in Fig. 1B. Equal amounts of protein (30 μg) were resolved by SDS-PAGE and probed with the indicated antibodies. Loading controls (GAPDH and α-TUBULIN as indicated) are shown for each membrane. Molecular weights are given in kDa. (*E*-*F*) Quantification of total p42/p44 (*E*) and phospho-p42/p44 (*F*) from (*A*-*D*), normalized to loading control. Phospho-p42/p44 is further normalized to the 0 HPS value for the respective genotype to visualize the temporal pattern within each genotype. Data are mean ± SD of three repeated densitometric measurements of a single membrane. No statistical comparison was performed. Error bars are shown only where they exceed the marker size. In (*F*), phospho-p42/p44 is higher in WT cells at 24–27 HPS, whereas no comparable increase is observed in the three knockout lines.

## SUPPLEMENTAL MOVIES

**Movie S1. Time-lapse recording of a TP53**^**−/−**^**/PER2**^**−/−**^ **cell expressing the PIP-FUCCI reporter**. Asynchronously growing *TP53*^−/−^*/PER2*^−/−^ HCT116 cells expressing PIP-FUCCI (CDT1^1−17^–NLS–HA–mVenus–P2A–mCherry–Geminin^1−110^) were imaged live from 12 to 96h post seeding. The tracked cell undergoes repeated rounds of nuclear division without cytokinesis, generating a multinucleated cell, while the reporter continues to oscillate between the CDT1 and Geminin states. These observations are consistent with continued cell cycle progression in a cell that does not complete division. Playback is at 7 frames per second. Scale bar, 25 μm. Related to Fig. 6*C* and *D*.

**Movie S2. Time-lapse recording of a second TP53**^**−/−**^**/PER2**^**−/−**^ **cell expressing the PIP-FUCCI reporter**. Imaging and reporter as in Movie S1, recorded from 0 to 96.25 h post seeding. The recording was acquired from a separate technical replicate well of the same experiment and shows the same behavior, with repeated nuclear division in the absence of cytokinesis and continued oscillation of the reporter. Playback is at 7 frames per second. Scale bar, 50 μm. Related to Fig. 6*C* and *D*.

