## Supplementary figures and images for "The circadian protein PERIOD2 and p53 redundantly maintain deoxynucleotide pools before DNA replication"

### Supplementary Figure 1

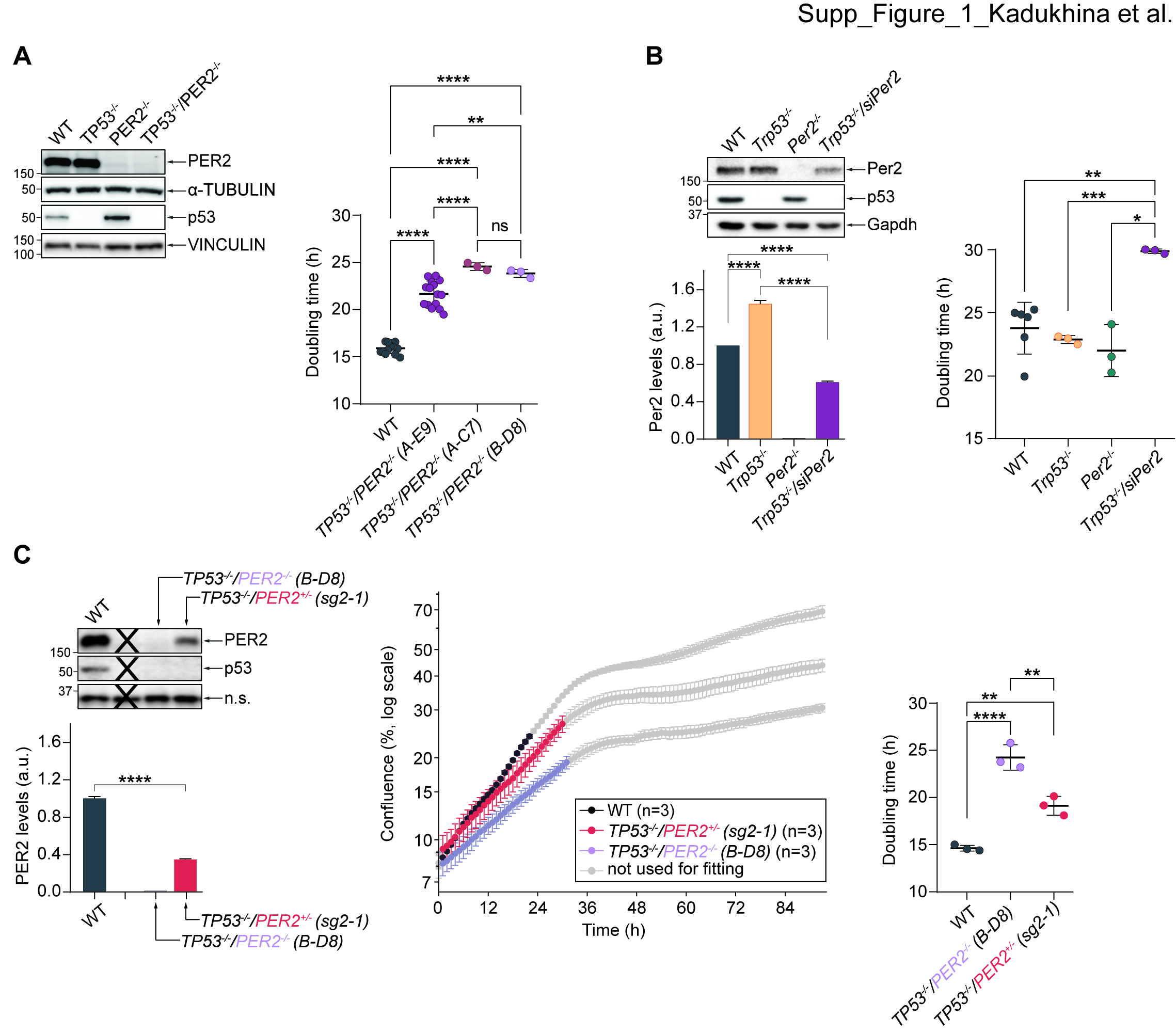

### Supplementary Figure 2

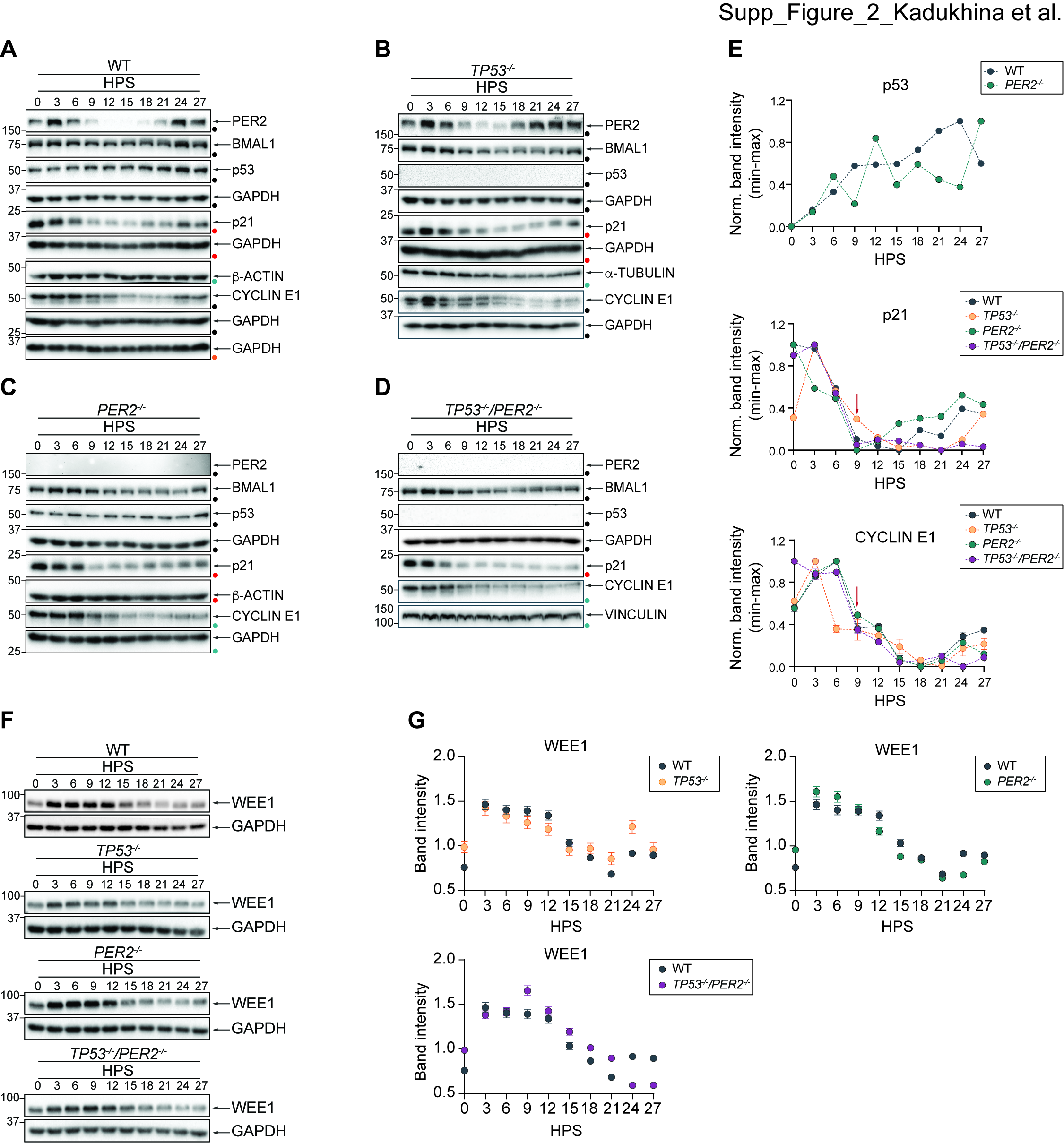

### Supplementary Figure 3

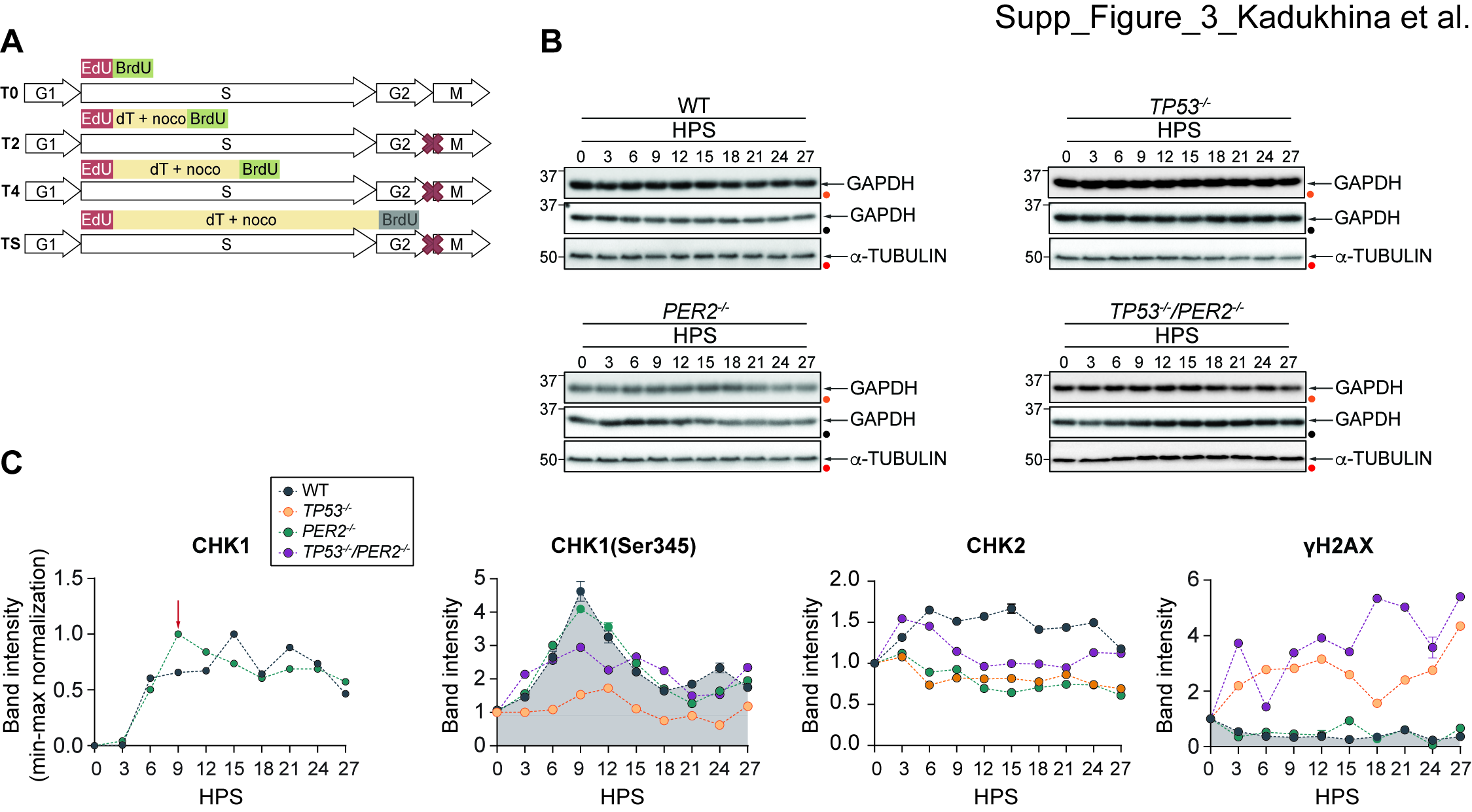

### Supplementary Figure 4

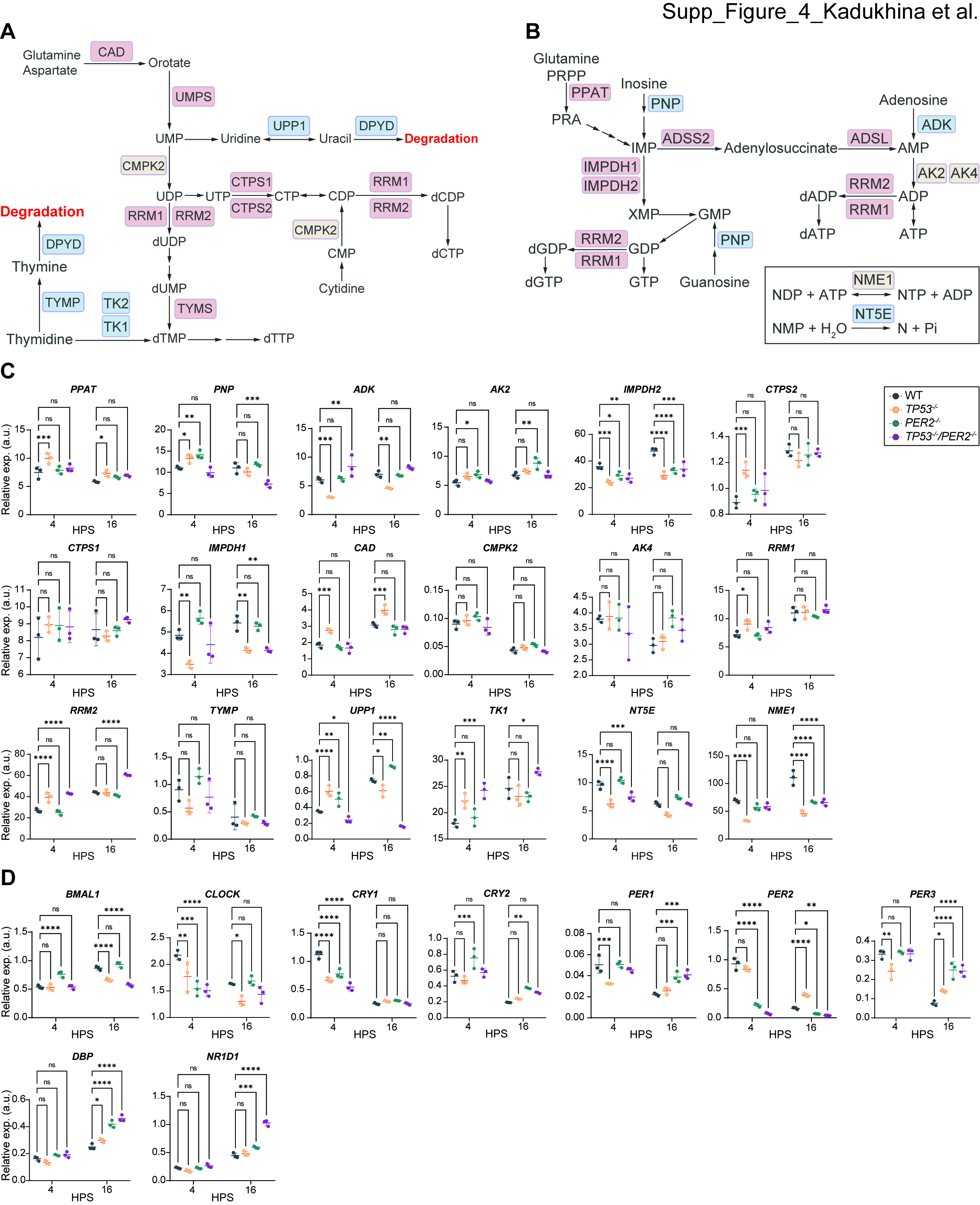

### Supplementary Figure 5

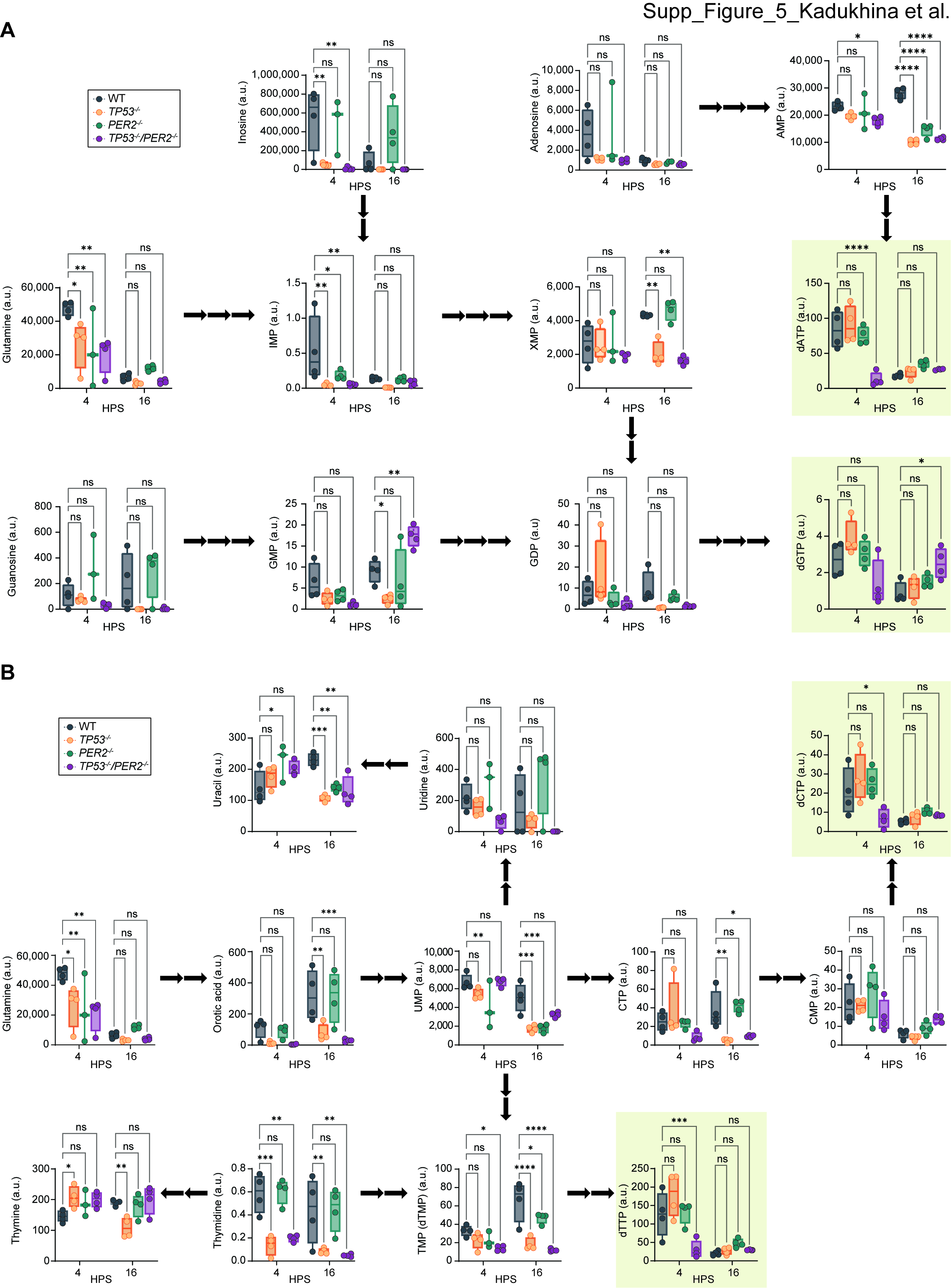

### Supplementary Figure 6

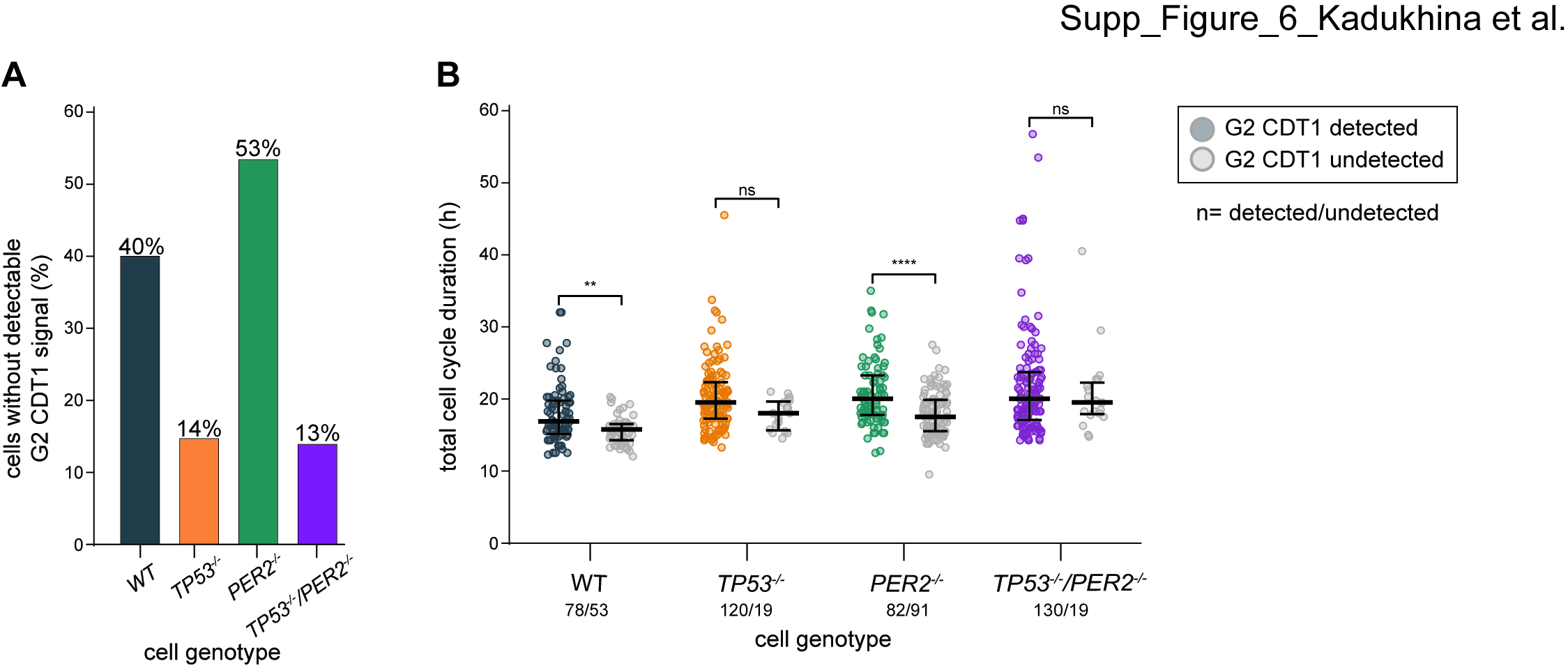

### Supplementary Figure 7

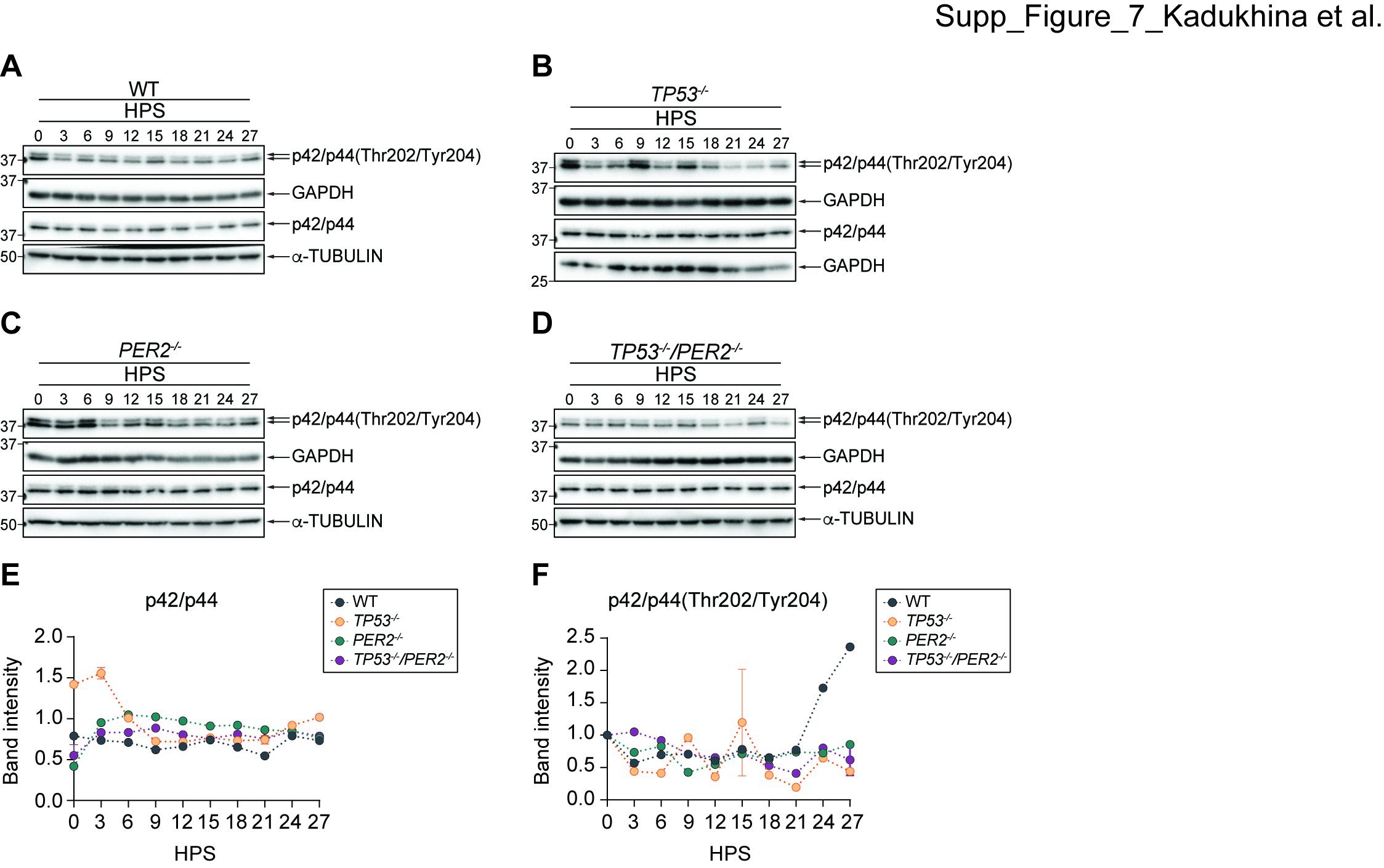
