## Supplementary Table 1 for "The circadian protein PERIOD2 and p53 redundantly maintain deoxynucleotide pools before DNA replication"

**Table S1.** **Pairwise comparisons of 53BP1 foci per nucleus.**

| **Comparison** | **EdU-negative p value** | **EdU-negative** | **EdU-positive p value** | **EdU-positive** |
| --- | --- | --- | --- | --- |
| WT vs *TP53*^-/-^ | 0.741 | ns | 0.0535 | ns |
| WT vs *PER2*^-/-^ | 1.10E-12 | **** | 1.81E-20 | **** |
| WT vs *TP53*^-/-^/ *PER2*^-/-^ | 1.48E-10 | **** | 2.18E-04 | *** |
| *TP53*^-/-^ vs *PER2*^-/-^ | 1.69E-06 | **** | 3.00E-24 | **** |
| *TP53*^-/-^ vs *TP53*^-/-^/ *PER2*^-/-^ | 4.36E-06 | **** | 4.19E-08 | **** |
| *PER2*^-/-^ vs *TP53*^-/-^/ *PER2*^-/-^ | 1 | ns | 3.32E-05 | **** |
