## Supplementary Table 2 for "The circadian protein PERIOD2 and p53 redundantly maintain deoxynucleotide pools before DNA replication"

**Table S2. Guide sequences used to generate PER2 knockout cell lines.**

| **Guide** | **Forward (5'→3')** | **Reverse (5'→3')** | **Target site (GRCh38)** |
| --- | --- | --- | --- |
| hPER2 sgRNA1 | CACCGGATCCTGTACATCTCTGACC | AAACGGTCAGAGATGTACAGGATCC | chr2:238,271,456–238,271,475, minus strand |
| hPER2 sgRNA2 | CACCGAGACGTGCCCTCCTACACCG | AAACCGGTGTAGGAGGGCACGTCTC | chr2:238,273,117–238,273,136, minus strand |
