## Supplementary Table 3 for "The circadian protein PERIOD2 and p53 redundantly maintain deoxynucleotide pools before DNA replication"

**Table S3. Antibodies used in this study.**

| **Antibody** | **Supplier** | **Catalog number** | **RRID** | **Dilution** |
| --- | --- | --- | --- | --- |
| **Immunoblotting** |  | | | |
| PER2 | Sigma-Aldrich | WH0008864M1 | AB_1842931 | 1:500 |
| BMAL1 | Santa Cruz Biotechnology | sc-365645 | AB_10841724 | 1:1000 |
| Cyclin E1 | Cell Signaling Technology | 20808 | AB_2783554 | 1:1000 |
| Cyclin A2 | Abcam | ab38 | AB_304084 | 1:500 |
| Cyclin B1 | Cell Signaling Technology | 4138 | AB_2072132 | 1:1000 |
| p53 | Cell Signaling Technology | 2527 | AB_10695803 | 1:1000 |
| p21 | Cell Signaling Technology | 2947 | AB_823586 | 1:1000 |
| CDK1 | Cell Signaling Technology | 77055 | AB_2716331 | 1:1000 |
| phospho-CDK1(Y15) | Cell Signaling Technology | 9111 | AB_331460 | 1:1000 |
| CHK2 | Cell Signaling Technology | 6334 | AB_11178526 | 1:1000 |
| phospho-CHK2(T68) | Cell Signaling Technology | 2661 | AB_331479 | 1:1000 |
| CHK1 | Cell Signaling Technology | 2345 | AB_10693648 | 1:1000 |
| phospho-CHK1(S345) | Cell Signaling Technology | 2348 | AB_331212 | 1:500 |
| H2A.X | Cell Signaling Technology | 7631 | AB_10860771 | 1:500 |
| phospho-histone H2A.X(Ser139) | Cell Signaling Technology | 60566 | AB_3754727 | 1:500 |
| Geminin | Cell Signaling Technology | 52508 | AB_3096494 | 1:1000 |
| CDT1 | Cell Signaling Technology | 8064 | AB_10896851 | 1:1000 |
| WEE1 | Cell Signaling Technology | 13084 | AB_2713924 | 1:1000 |
| phospho-p44/42 MAPK (Erk1/2)(Thr202/Tyr204) | Cell Signaling Technology | 4370 | AB_2315112 | 1:1000 |
| p44/42 MAPK (Erk1/2) | Cell Signaling Technology | 4695 | AB_390779 | 1:1000 |
| GAPDH | ABclonal Technology | AC002 | AB_2736879 | 1:2000 |
| β-actin | Cell Signaling Technology | CST 4967 | AB_330288 | 1:1000 |
| α-tubulin | Sigma-Aldrich | T9026 | AB_477593 | 1:1000 |
| Vinculin | Cell Signaling Technology | CST 13901 | AB_2728768 | 1:2000 |
| Anti-mouse HRP-conjugated F(ab’)2 | Thermo Fisher Scientific | A16072 | AB_2534745 | 1:5000 |
| Anti-rabbit HRP-conjugated F(ab’)2 | Thermo Fisher Scientific | A16104 | AB_2534776 | 1:5000 |
| **Flow cytometry** |  | | | |
| Anti-BrdU (clone MoBU-1) | Thermo Fisher Scientific | B35141 | AB_2536441 | 1:1000 |
| F(ab’)2 anti-mouse Alexa Fluor 488 | Thermo Fisher Scientific | A-11017 | AB_2534084 | 1:2000 |
| **Immunofluorescence** |  |  | | |
| 53BP1 | Novus Biologicals | NB100-304 | AB_350221 | 1:250 |
| Phospho-histone H3(Ser10) | Signalway Antibody (SAB Biotech) | 11184 | AB_895409 | 1:250 |
| XFD488 Phalloidin (F-actin) | AAT Bioquest | 23153 |  | 1:500 |
| F(ab’)2 anti-mouse Alexa Fluor 488 | Thermo Fisher Scientific | A-11017 | AB_2534084 | 1:500 |
| F(ab’)2 anti-rabbit Alexa Fluor 555 | Thermo Fisher Scientific | A-21429 | AB_2535850 | 1:500 |
