## Supplementary Table 4 for "The circadian protein PERIOD2 and p53 redundantly maintain deoxynucleotide pools before DNA replication"

**Table S4. Primer sequences used for reverse transcription quantitative PCR.**

| **Gene** | **Primer** | **Sequence (5′ to 3′)** | **Product (bp)** |
| --- | --- | --- | --- |
| ***AK2*** | Forward | AGCCCATGAAAGATGACATCAC | 230 |
|  | Reverse | CATAACCAAGTCTTTACATGTGGC |  |
| ***AK4*** | Forward | TGGATTCACCCTCCTAGCGGAA | 141 |
|  | Reverse | CTGTCTTAGCCTGGCAGCAACT |  |
| ***CAD*** | Forward | TGCACTAGACAGCCAAGAGTAT | 225 |
|  | Reverse | AACAAGCAGGGCTGGTTATGG |  |
| ***CMPK2*** | Forward | TTGCCATCGAAGGACTGGAT | 243 |
|  | Reverse | TGCTGTGCCAGTACCTGTCT |  |
| ***CTPS1*** | Forward | CCTGTCCAGGCCTATCAAGC | 219 |
|  | Reverse | GGTCTCTTGAAGAATCATCCGCTA |  |
| ***CTPS2*** | Forward | CATCGGTTCGAGGTAAACCC | 221 |
|  | Reverse | GCATTCAGGTTCCCAGTTGC |  |
| ***DPYD*** | Forward | CCACTTCGGCCAAGAAATTAG | 162 |
|  | Reverse | CTGCACATTTCAGGCATCTCAT |  |
| ***PNP*** | Forward | GCCCAATGATGAAAGGTTTGGA | 177 |
|  | Reverse | ACACGACATTCTGCCACAGT |  |
| ***PPAT*** | Forward | TTGTCAGCCCTTCGTTGTTG | 224 |
|  | Reverse | CCTTCATCAAGTTTTTAATCCTGGC |  |
| ***RRM1*** | Forward | ACCAGCAAAGATGAGGTTGC | 205 |
|  | Reverse | CAATTCCAATGGGGCGATGG |  |
| ***RRM2*** | Forward | ACTATGCTCTCCCTCCGTGT | 191 |
|  | Reverse | GCTGCTTTAGTTTTCGGCTCC |  |
| ***TK1*** | Forward | GGGGCAGATCCAGGTGATTC | 167 |
|  | Reverse | CCATGGTGTTCCGGTCATGT |  |
| ***TK2*** | Forward | GCATACTCGTCCTCAGGTGTC | 202 |
|  | Reverse | CTCAGGATTGGTCCGAAGGT |  |
| ***TYMP*** | Forward | ACAAGCATTCCACAGGGGGT | 189 |
|  | Reverse | GCAGCACTTGCATCTGCTCTG |  |
| ***UMPS*** | Forward | ACACTAGAGCAGCGGTTAGA | 248 |
|  | Reverse | CTCTGCTGCTTCCAGACGAT |  |
| ***UPP1*** | Forward | ATCTGTGCGGGAACTGACC | 182 |
|  | Reverse | TCCAGACCTATCCCACCAGAA |  |
| ***ADSS2*** | Forward | TGATGGCTTCTCTGAGAGGTTT | 177 |
|  | Reverse | TTTGGTGGTCCATGTAGGGC |  |
| ***ADSL*** | Forward | CGAGCCAGTCTACCCACATTA | 230 |
|  | Reverse | ATCTTGTCAAGCTGCTCTACCTTAT |  |
| ***IMPDH2*** | Forward | TGAGCTTGTGGCCATCATTG | 185 |
|  | Reverse | CCTGGGAAGAGTCCAAAACC |  |
| ***NME1*** | Forward | GCATACAAGTTGGCAGGAACA | 158 |
|  | Reverse | AAAGCAATGTGGTCTGCCCT |  |
| ***TYMS*** | Forward | GATGCCAATGGATCCCGAG | 146 |
|  | Reverse | ACTCCCTGTCCTGAATAATCTGA |  |
| ***NT5E*** | Forward | GGGAGGACACTCCAACACATT | 247 |
|  | Reverse | TGCTTTTATGCTTGGATCTTCAGG |  |
| ***ADK*** | Forward | TCGAATATCATGCTGGTGGCT | 236 |
|  | Reverse | AGCTATGAGGGACCTGTTGTC |  |
| ***IMPDH1*** | Forward | CGTGCCCTACCTCATAGCAG | 170 |
|  | Reverse | GCCGCTTTTCGTAAGAGTGC |  |
| ***PER2*** | Forward | GCCACGAGAATGAAATCCGC | 333 |
|  | Reverse | CGCCTGACTGCAGGATCTTT |  |
| ***DBP*** | Forward | GACCTTTGAACCCGACCCA | 169 |
|  | Reverse | CCAGTATTTCTCATCCTTCTGCTCC |  |
| ***CRY1*** | Forward | GCAGTTGCTTGCTTCCTGACAC | 135 |
|  | Reverse | GACAGCCACATCCAACTTCCAG |  |
| ***NR1D1*** | Forward | TGACCAAGTCACCCTGCTTAAG | 59 |
|  | Reverse | AAGCAAAGCGCACCATCA |  |
| ***CRY2*** | Forward | AGGAGAACCACGACGAGACCTA | 134 |
|  | Reverse | CCGTTCCAAGTGCTTATCCAGG |  |
| ***PER1*** | Forward | ACCAAGAAAGATCCGCCGTC | 486 |
|  | Reverse | TTTGGATCGGCAGTGGTGTC |  |
| ***PER3*** | Forward | AAACACAGATACCTTTGTGGCA | 378 |
|  | Reverse | GTGAGACAGCAAGGTTCCGA |  |
| ***CLOCK*** | Forward | AGTTCAGCAACCATCTCAGGCTCA | 154 |
|  | Reverse | TTGCTGGTGATGTGACTGAGGGAA |  |
| ***BMAL1*** | Forward | TCATTCTCAGGGCAGCAGATGGAT | 176 |
|  | Reverse | GAGCTGCTCCTTGACTTTGGCAAT |  |
| ***TBP*** | Forward | CACGAACCACGGCACTGATT | 89 |
|  | Reverse | TTTTCTTGCTGCCAGTCTGGAC |  |
